# Chondroitin 4-sulfation links extracellular matrix composition to mitochondrial bioenergetics during palatal morphogenesis

**DOI:** 10.64898/2026.12.07.771877

**Authors:** Mika Yokoyama, Hisham Shamma, Deyang Wu, Yuka Yoshida, Yuki Shiraishi, Hiroshi Kurosaka, Takashi Yamashiro, Toshihiro Inubushi

**Affiliations:** Department of Orthodontics and Dentofacial Orthopedics, The University of Osaka Graduate School of Dentistry, Osaka, Japan

**Keywords:** chondroitin 4-sulfation, extracellular matrix, mitochondrial bioenergetics, oxidative phosphorylation, palatal morphogenesis, cleft palate

## Abstract

Extracellular matrix (ECM) composition is essential for tissue morphogenesis, yet whether specific ECM modifications regulate cellular bioenergetics during embryonic development remains unclear. Here, we show that loss of the chondroitin 4-O-sulfotransferase CHST11 disrupts palatal shelf elevation, causing a high-arched palate and incompletely penetrant cleft palate in mice. *Chst11* deficiency impaired mitochondrial oxidative phosphorylation, reduced ATP availability, and decreased proliferation of palatal mesenchymal cells. Pharmacological enhancement of mitochondrial function improved ATP availability and mesenchymal proliferation and reduced the observed incidence of cleft palate, whereas inhibition of oxidative phosphorylation disrupted palatal morphogenesis. BMP signaling promoted *Chst11* expression, while CHST11-dependent chondroitin sulfation contributed to BMP responsiveness. Both *Chst11* deficiency and pharmacological inhibition of BMP signaling attenuated mTORC1 signaling, and mTORC1 inhibition recapitulated key metabolic and developmental abnormalities. Together, these findings identify CHST11-dependent chondroitin 4-sulfation as a link between extracellular matrix composition and mitochondrial bioenergetics and reveal a regulatory framework coupling developmental signaling, metabolism, and morphogenesis.

## Introduction

Cleft palate is one of the most common congenital craniofacial malformations and results from the disruption of palatal shelf growth, elevation, or fusion during embryogenesis (Dixon, Marazita, Beaty, & Murray, 2011; Lan, Xu, & Jiang, 2015; Murray, 2002). Although cleft palate is widely recognized as a multifactorial disorder arising from complex interactions between genetic and environmental factors, the molecular mechanisms that coordinate tissue morphogenesis remain incompletely understood (Dixon et al., 2011; Martinelli, Palmieri, Carinci, & Scapoli, 2020). In particular, how biochemical composition of the extracellular matrix (ECM) integrates developmental signaling with cellular metabolism during palatogenesis remains largely unknown. The extracellular matrix is not merely a structural scaffold but also an active regulator of tissue morphogenesis (Frantz, Stewart, & Weaver, 2010; Rozario & DeSimone, 2010). Proteoglycans (PGs), consisting of core proteins decorated with glycosaminoglycan (GAG) chains, modulate the distribution, stability, and receptor accessibility of morphogens within developing tissues (Couchman & Pataki, 2012; Iozzo & Schaefer, 2015; Yan & Lin, 2009). Among these GAGs, chondroitin sulfate (CS) is a major component of extracellular matrices in developing tissues, particularly cartilage, and its biological functions are strongly influenced by the position and extent of sulfation along the CS chains (Lohmander, 1988; Nandini & Sugahara, 2006; Soares da Costa, Reis, & Pashkuleva, 2017). These sulfation-dependent structural modifications influence the interactions of CS with growth factors, cytokines, and cell-surface receptors, thereby modulating extracellular signaling (Nandini & Sugahara, 2006; Soares da Costa et al., 2017; B. Zhang & Chi, 2021).

Previous studies have implicated CS and Chondroitin sulfate proteoglycans (CSPG) in palatal development. CSPGs on the apical surface of medial edge epithelial cells contribute to palatal shelf adhesion, and disruption of CSPG synthesis or enzymatic degradation of CS impairs palatal shelf adhesion in organ culture (Gato et al., 2002). Several individual CSPGs have been implicated in distinct aspects of palatal and craniofacial development. Biglycan and decorin are expressed in the developing palatal shelves and have been associated with palatal adhesion (Ibrahim, Serrano, Ruest, & Svoboda, 2017), whereas ADAMTS-mediated versican proteolysis is required for palatal mesenchymal proliferation and normal palatal shelf morphogenesis (Enomoto et al., 2010). In addition, genetic loss of aggrecan causes severe skeletal abnormalities, including cleft palate, further supporting an essential role for CSPG-rich extracellular matrices in craniofacial development (Watanabe et al., 1994). Beyond individual CSPGs, alterations in CS chain biosynthesis have also been implicated in palatal development. For example, mice deficient in chondroitin sulfate N-acetylgalactosaminyltransferase-1, an enzyme involved in CS chain biosynthesis, exhibit reduced CS production, thinner palatal shelves, and cleft palate with low penetrance (Ida-Yonemochi et al., 2018). Together, these studies highlight the importance of CSPG-rich extracellular matrices in coordinating epithelial and mesenchymal processes during palatal morphogenesis.

In humans, mutations in CHSY1, which encodes chondroitin sulfate synthase 1, cause Temtamy preaxial brachydactyly syndrome, a disorder characterized by limb malformations, facial dysmorphism, dental anomalies, and variable craniofacial abnormalities including high-arched palate or cleft palate (Li et al., 2010; Tian et al., 2010). Despite these observations, the molecular mechanisms by which specific modifications of CS chains, particularly their sulfation patterns, regulate palatal morphogenesis remain poorly understood.

Chondroitin 4-O-sulfotransferase-1 (CHST11/C4ST1) catalyzes the transfer of sulfate to the 4-position of N-acetylgalactosamine residues in chondroitin, thereby contributing to the generation of 4-O-sulfated CS structures, including chondroitin 4-sulfate (C4S) (Klüppel, Wight, Chan, Hinek, & Wrana, 2005; Yamauchi et al., 2000). *Chst11* was originally identified as a BMP-responsive gene, and subsequent genetic studies showed that C4ST1/CHST11 is required for chondrocyte development, cartilage morphogenesis, and growth factor signaling during skeletal development (Klüppel, Vallis, & Wrana, 2002; Klüppel et al., 2005). However, the specific role of CHST11 in palatal morphogenesis and the cellular mechanisms underlying its developmental functions remain poorly understood. Whether CHST11-dependent chondroitin 4-sulfation regulates developmental signaling during palatogenesis also remains unknown.

In parallel, developmental metabolism has emerged as a fundamental regulator of embryogenesis and cell-fate control (Folmes & Terzic, 2014; Tippetts, Sieber, & Solmonson, 2023). Rather than simply supplying ATP, cellular metabolism can influence cell proliferation, differentiation, migration, and morphogenetic behavior by integrating energetic state with developmental signaling networks (Bhattacharya, Azambuja, & Simoes-Costa, 2020; Bhattacharya, Khan, & Simoes-Costa, 2021; Folmes, Dzeja, Nelson, & Terzic, 2012; Shyh-Chang, Daley, & Cantley, 2013). Recent work has further linked BMP signaling to metabolic regulation during craniofacial morphogenesis; altered BMP–SMAD activity in cranial neural crest cells was shown to modulate glycolytic lactate production and histone lactylation, thereby affecting midfacial development (Yang et al., 2024). In addition, extracellular matrix cues have been linked to mitochondrial homeostasis and metabolic plasticity (Urra et al., 2021; H. Zhang et al., 2024). These observations raise the possibility that the extracellular matrix not only shapes developmental signaling but also regulates the metabolic capacity of developing cells. However, whether specific biochemical modifications of the extracellular matrix couple developmental signaling to mitochondrial bioenergetics during embryonic morphogenesis remains largely unknown.

Here, we demonstrate that CHST11-dependent chondroitin 4-sulfation contributes to palatal shelf elevation and the maintenance of mitochondrial respiratory capacity and ATP availability. Our findings support a model in which reciprocal regulation between BMP signaling and CHST11-dependent chondroitin 4-sulfation contributes to mitochondrial bioenergetics, with mTORC1 signaling emerging as a potential mediator of this relationship. Pharmacological enhancement of mitochondrial function improves ATP availability and mesenchymal proliferation and reduces the observed incidence of cleft palate in *Chst11*-deficient embryos, whereas inhibition of oxidative phosphorylation disrupts palatal morphogenesis. Collectively, our findings identify chondroitin 4-sulfation as a molecular link between extracellular matrix composition and mitochondrial bioenergetics and reveal a regulatory framework through which the biochemical composition of the extracellular matrix helps developing tissues meet the bioenergetic demands of morphogenesis.

## Results

### Chst11 deficiency disrupts craniofacial growth and palatal morphogenesis

Previous studies have demonstrated that homozygous *Chst11* knockout mice exhibit severe skeletal abnormalities, including a small rib cage, a kinked vertebral column, markedly shortened limbs, and a dome-shaped skull (Klüppel et al., 2005). However, the contribution of CHST11 to craniofacial morphogenesis, particularly palatal development, remains poorly understood. To investigate the role of CHST11-dependent chondroitin 4-sulfation during palatogenesis, we analyzed *Chst11* knockout mice homozygous for the knockout-first (tm1a) allele.

Consistent with previous reports, homozygous *Chst11* knockout mice (hereafter referred to as *Chst11-KO*) died shortly after birth and exhibited severe skeletal abnormalities, including markedly shortened limbs (Fig. 1A). Notably, *Chst11* deficiency was also associated with pronounced craniofacial hypoplasia. At embryonic day (E)18.5, *Chst11-KO* embryos exhibited hypoplasia of both the maxilla and mandible (Fig. 1A), with contrast-enhanced micro-computed tomography revealing apparent shortening of these structures along the anterior–posterior axis (Fig. 1B).

**Figure 1.**
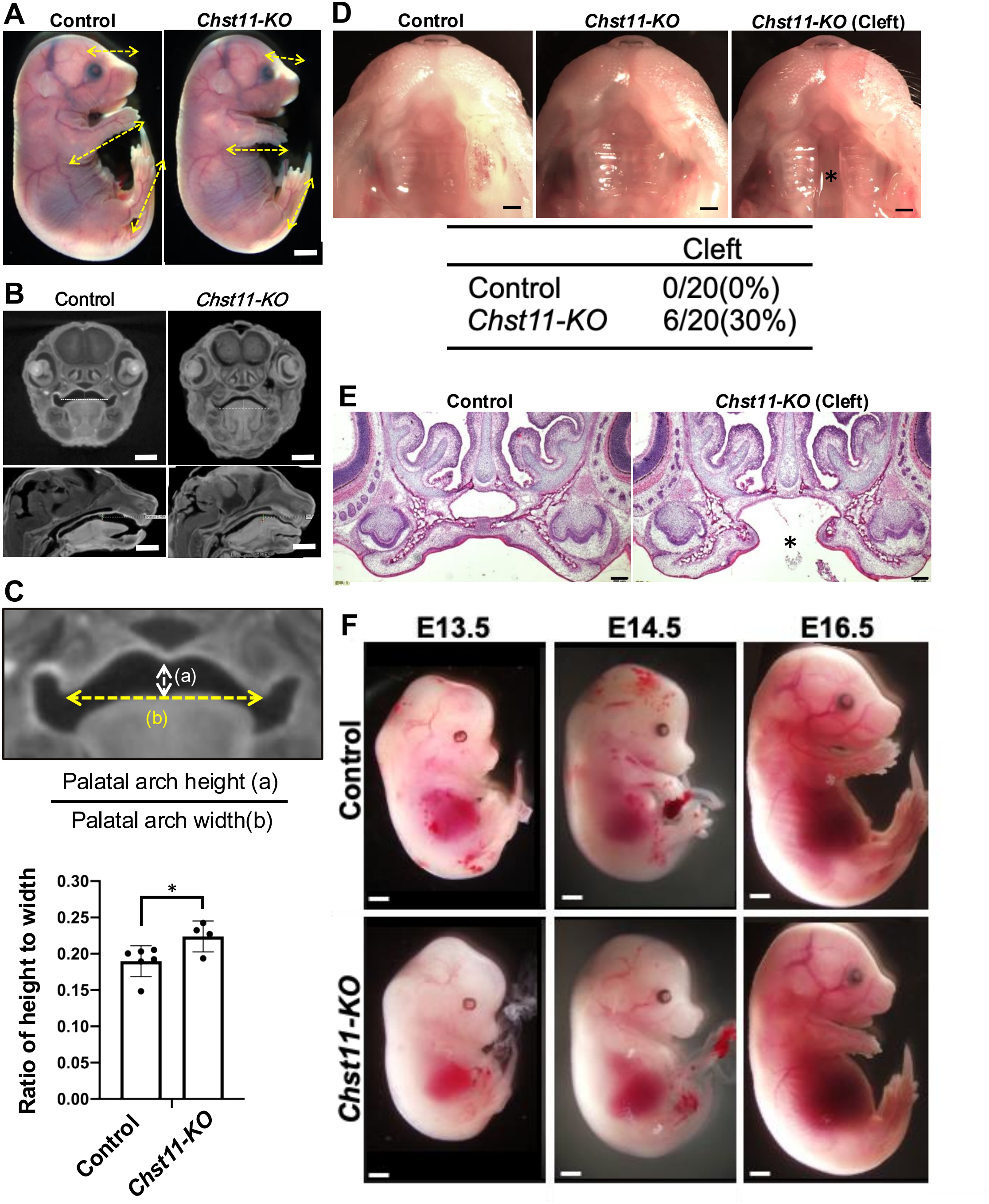
*Chst11* deficiency causes craniofacial hypoplasia and defective palatal morphogenesis. (A) Gross morphology of E18.5 control and *Chst11-KO* embryos. *Chst11-KO* embryos exhibit generalized skeletal abnormalities, including craniofacial hypoplasia and shortened limbs. Yellow arrows indicate representative skeletal abnormalities. Scale bar, 1 mm. Representative images from five biologically independent embryos. (B) Contrast-enhanced micro-computed tomography (micro-CT) images of E18.5 embryos. Coronal (upper) and sagittal (lower) sections illustrate craniofacial morphological abnormalities, including apparent shortening of the maxilla and mandible along the anterior–posterior axis in *Chst11-KO* embryos. Scale bars, 1,000 μm (upper panels) and 1,500 μm (lower panels). Representative images from at least four biologically independent embryos. (C) Quantification of palatal morphology in E18.5 embryos without overt cleft palate. The upper panel illustrates the measurements used to determine palatal arch height (a) and palatal arch width (b). The lower panel shows the palatal height-to-width ratio. Only embryos with an intact secondary palate were included in the morphometric analysis. Each dot represents one biologically independent embryo (control, n = 6; *Chst11-KO*, n = 4). (D) Representative oral views of the secondary palate at E18.5. Cleft palate was observed in 6 of 20 untreated *Chst11-KO* embryos (30%). The asterisk indicates the cleft. Representative images from at least six biologically independent embryos. Scale bars, 500 μm. (E) Representative hematoxylin and eosin (H&E)-stained coronal sections through the secondary palate at E16.5. The asterisk indicates the cleft. Representative images from at least five biologically independent embryos. Scale bars, 200 μm. (F) Representative gross morphology of control and *Chst11-KO* embryos at E13.5, E14.5, and E16.5. Craniofacial hypoplasia becomes apparent by E16.5. Scale bars, 1 mm. Representative images from at least five biologically independent embryos. Data in (C) are presented as mean ± SD. Statistical significance was determined using a two-tailed unpaired Welch’s t-test (*P = 0.0442*). \**P < 0.05*.

Palatal abnormalities were evident even in the absence of overt clefting. Morphometric analysis of embryos with fused palates revealed a significantly increased palatal height-to-width ratio in *Chst11-KO* embryos compared with controls, indicating a high-arched palate despite successful palatal fusion (Fig. 1C). In addition, overt cleft palate was observed in approximately 30% of untreated *Chst11-KO* embryos (6/20), demonstrating incomplete penetrance of the cleft palate phenotype (Fig. 1D). Together, these observations indicate that *Chst11* deficiency disrupts palatal morphogenesis across a spectrum of phenotypic severity, ranging from high-arched palate to overt clefting.

These morphological abnormalities were accompanied by alterations in the sulfated extracellular matrix of developing craniofacial tissues. Consistent with the established role of CHST11 in chondroitin 4-O-sulfation, Alcian Blue staining was markedly reduced in the growth plate cartilage of *Chst11-KO* embryos. A comparable reduction was observed throughout the craniofacial cartilages, consistent with alterations in extracellular matrix glycosaminoglycan composition (Supplementary Fig. S1A). In contrast, Alizarin Red staining revealed defects in palatal bone formation only in embryos exhibiting cleft palate (Supplementary Fig. S1B), suggesting that impaired palatal ossification is associated with the cleft phenotype rather than being a uniform consequence of *Chst11* deficiency. Histological examination at E16.5 further showed that the overall tissue architecture of the palatal shelves was largely preserved, even in embryos exhibiting cleft palate (Fig. 1E).

The craniofacial phenotype became more pronounced as embryonic development progressed. Although gross craniofacial abnormalities were not apparent at E13.5 or E14.5, hypoplasia of the jaws and shortening of the limbs became readily detectable by E16.5 (Fig. 1F). These observations suggest that the morphological consequences of *Chst11* deficiency become increasingly evident during later stages of craniofacial development.

Importantly, the palatal abnormalities could not be readily explained by gross alterations in oral cavity dimensions. Because mandibular hypoplasia and abnormal tongue positioning can contribute to secondary cleft palate, we examined tongue height and mouth width in *Chst11-KO* embryos. Neither parameter differed significantly between control and *Chst11-KO* embryos despite the presence of maxillomandibular hypoplasia (Supplementary Fig. S2). These findings suggest that alterations in these anatomical parameters alone are unlikely to fully account for the palatal phenotype.

Collectively, these findings demonstrate that *Chst11* deficiency disrupts both craniofacial growth and palatal morphogenesis, producing high-arched palate even in embryos without overt clefting, as well as incompletely penetrant cleft palate. The persistence of palatal abnormalities without significant changes in tongue height or mouth width suggests that CHST11 may also contribute to developmental processes within the palatal tissues themselves.

### Chst11 is predominantly expressed in the palatal mesenchyme during palatogenesis

The palatal abnormalities observed in *Chst11*-deficient embryos raised the question of where CHST11 functions during palatal morphogenesis. Whole-mount in situ hybridization revealed robust *Chst11* expression throughout the developing palatal shelves at E14.0, coinciding with the period of palatal shelf elevation and elongation (Fig. 2A). By E15.5, *Chst11* expression became enriched in the region of the medial epithelial seam and the palatal rugae (Fig. 2A). Notably, the distribution of *Chst11* substantially overlapped with that of *Bmp4*, suggesting a potential relationship between CHST11 and BMP signaling during palatogenesis (Fig. 2A).

**Figure 2.**
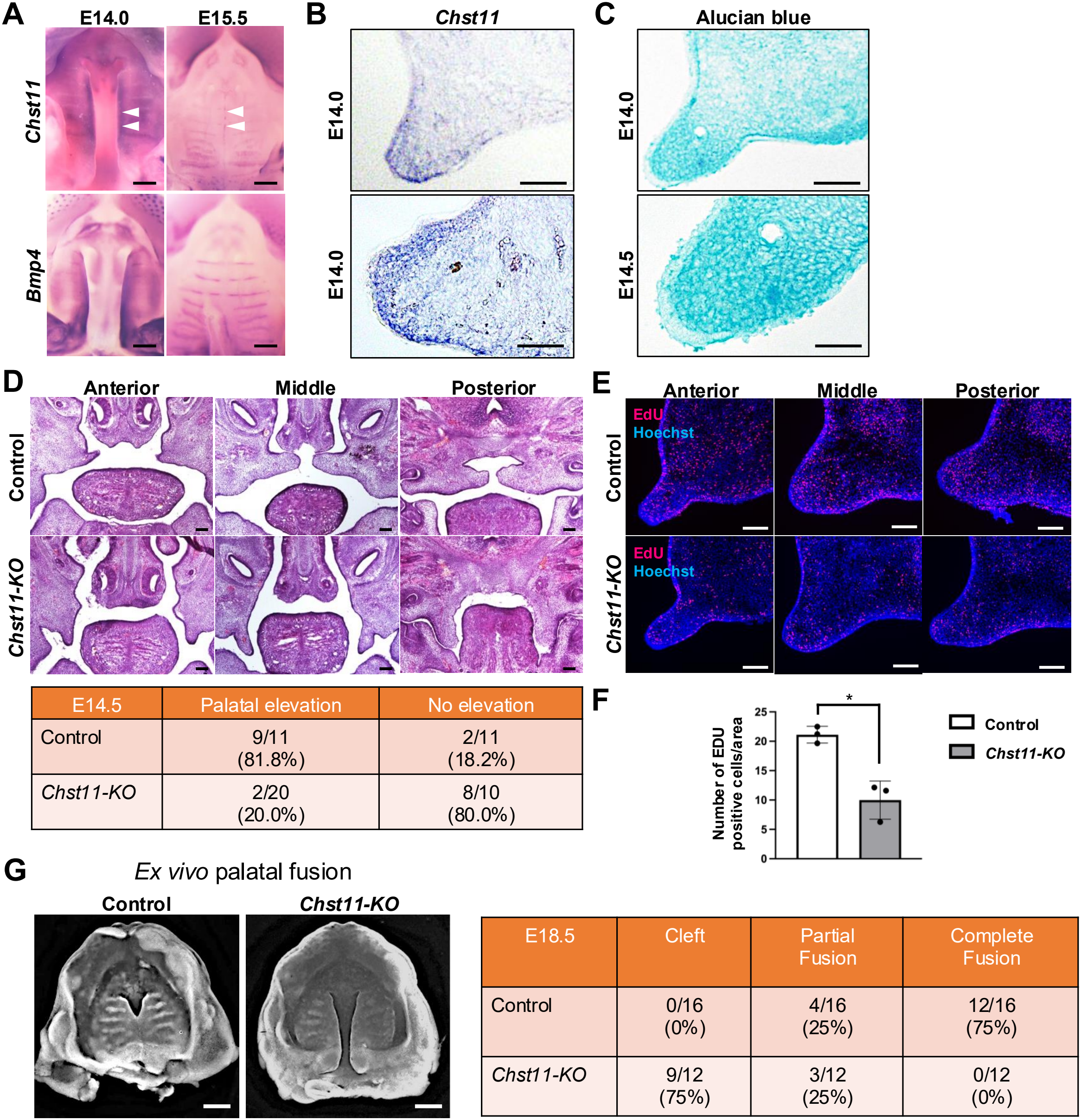
*Chst11* deficiency is associated with reduced palatal mesenchymal proliferation and delayed shelf elevation. (A) Whole-mount in situ hybridization showing the expression patterns of *Chst11* and *Bmp4* at E14.0, during the period of palatal shelf elevation, and at E15.5, following palatal shelf fusion. Arrowheads indicate *Chst11* expression in the developing palatal shelves at E14.0 and in the region of the medial epithelial seam and palatal rugae at E15.5. Representative images from at least three biologically independent embryos. Scale bars, 500 μm. (B) In situ hybridization on coronal sections at E14.0 showing predominant *Chst11* expression in the palatal mesenchyme. Representative images from at least three biologically independent embryos. Scale bars, 100 μm (upper panels) and 50 μm (lower panels). (C) Alcian Blue staining of coronal sections at E14.0 showing prominent staining within the developing palatal shelves, consistent with the presence of sulfated glycosaminoglycans. Representative images from at least three biologically independent embryos. Scale bars, 100 μm (upper panels) and 50 μm (lower panels). (D) Representative H&E-stained coronal sections through the anterior, middle, and posterior regions of the developing palate at E14.5. The table summarizes the frequency of palatal shelf elevation in control and *Chst11-KO* embryos (control, 9/11; *Chst11-KO*, 2/10). Representative images from at least ten biologically independent embryos. Scale bars, 100 μm. (E) EdU incorporation assay in the palatal mesenchyme at E14.0. EdU-positive cells are shown in red, and nuclei are counterstained with Hoechst (blue). Scale bar, 100 μm. Representative images from three biologically independent embryos per genotype. (F) Representative EdU staining of the anterior, middle, and posterior regions of the developing palate. Quantitative analysis of EdU-positive mesenchymal cells was performed in the middle region of the palatal shelves. Data are presented as mean ± SD. Each dot represents one biologically independent embryo (n = 3 per genotype). Statistical significance was determined using a two-tailed unpaired Welch’s t-test (*P = 0.0155*). \**P < 0.05*. **(G)** Ex vivo rotary culture of isolated maxillary explants from control and *Chst11*-*KO* embryos. The accompanying table summarizes the frequencies of cleft palate, partial fusion, and complete fusion. Complete palatal fusion was observed in 12 of 16 control explants but in none of the 12 *Chst11*-*KO* explants.

The expression of *Chst11* was predominantly associated with the palatal mesenchyme. Examination of coronal sections revealed strong *Chst11* expression in mesenchymal tissues, whereas expression in the overlying epithelium was relatively weak (Fig. 2B). Consistently, Alcian Blue staining revealed abundant sulfated glycosaminoglycans throughout the developing palatal shelves (Fig. 2C), indicating the presence of a sulfated extracellular matrix during palatal morphogenesis.

The importance of CHST11 in neural crest-derived tissues was further supported by conditional genetic deletion. Epithelial-specific deletion of *Chst11* using K14-Cre did not produce detectable palatal abnormalities at birth. In contrast, deletion in neural crest-derived tissues using Wnt1-Cre resulted in cleft palate in 37.5% (3/8) of embryos, resembling the incompletely penetrant phenotype observed in conventional *Chst11* knockout mice (Supplementary Fig. S3). Together, these findings indicate that *Chst11* is predominantly expressed in the palatal mesenchyme and support an important role for CHST11 in neural crest-derived tissues during palatal development.

### Chst11 deficiency is associated with reduced mesenchymal proliferation and delayed palatal shelf elevation

The requirement for CHST11 during palatal morphogenesis became evident during the critical period of palatal shelf elevation. At E14.5, palatal shelves had elevated above the tongue in 9 of 11 control embryos, whereas only 2 of 10 *Chst11-KO* embryos exhibited completed shelf elevation (Fig. 2D). Notably, impaired shelf elevation was observed more frequently than overt cleft palate, suggesting that delayed palatal shelf elevation represents a prominent developmental abnormality associated with *Chst11* deficiency.

This morphological defect was accompanied by reduced proliferation of the palatal mesenchyme. EdU staining revealed reduced mesenchymal proliferation in *Chst11*-KO palatal shelves, and quantitative analysis of the middle region confirmed a significant reduction in EdU-positive mesenchymal cells (*P = 0.0155*; Fig. 2E, F). In contrast, TUNEL-positive cells were rarely detected, and quantitative analysis revealed no significant difference between control and *Chst11*-*KO* embryos (*P = 0.8550*; Supplementary Fig. S4). These findings suggest that impaired mesenchymal proliferation, rather than increased apoptosis, contributes to defective palatal shelf development.

The palatal defect persisted even in the absence of surrounding craniofacial structures. In an ex vivo rotary culture system using isolated maxillary explants lacking the brain, mandible, and tongue, 75% (12/16) of control explants achieved complete palatal fusion, whereas the remaining 25% (4/16) exhibited partial fusion (Fig. 2G). In contrast, none of the *Chst11-KO* explants achieved complete fusion (0/12); 75% (9/12) exhibited persistent clefting, and 25% (3/12) showed partial fusion. These findings indicate that *Chst11*-deficient maxillary–palatal tissues retain a defect in palatal morphogenesis that cannot be explained solely by abnormalities of the mandible or tongue.

Collectively, these findings establish an important role for CHST11 in palatal mesenchymal development. *Chst11* deficiency is associated with reduced mesenchymal proliferation and delayed palatal shelf elevation, providing a developmental basis for the cleft palate phenotype.

### Chst11 deficiency compromises mitochondrial bioenergetics during palatal development

To explore the molecular basis of impaired mesenchymal proliferation in *Chst11*-deficient palatal tissues, we performed cap analysis of gene expression (CAGE) using RNA isolated from E14.0 palatal shelves. Given the rapid progression of palatal morphogenesis and the potential variability in developmental timing among litters, we prioritized littermate-matched comparisons. Two control– *Chst11-KO* littermate pairs obtained from independent litters were analyzed (n = 2 embryos per genotype). Hierarchical clustering of CAGE-derived expression profiles separated the samples according to genotype. Using edgeR, we identified 594 candidate differentially expressed genes with an absolute log2 fold change > 0.5 and a nominal P value < 0.05, including 246 upregulated and 348 downregulated genes in *Chst11-KO* palatal shelves relative to controls (Fig. 3A).

**Figure 3.**
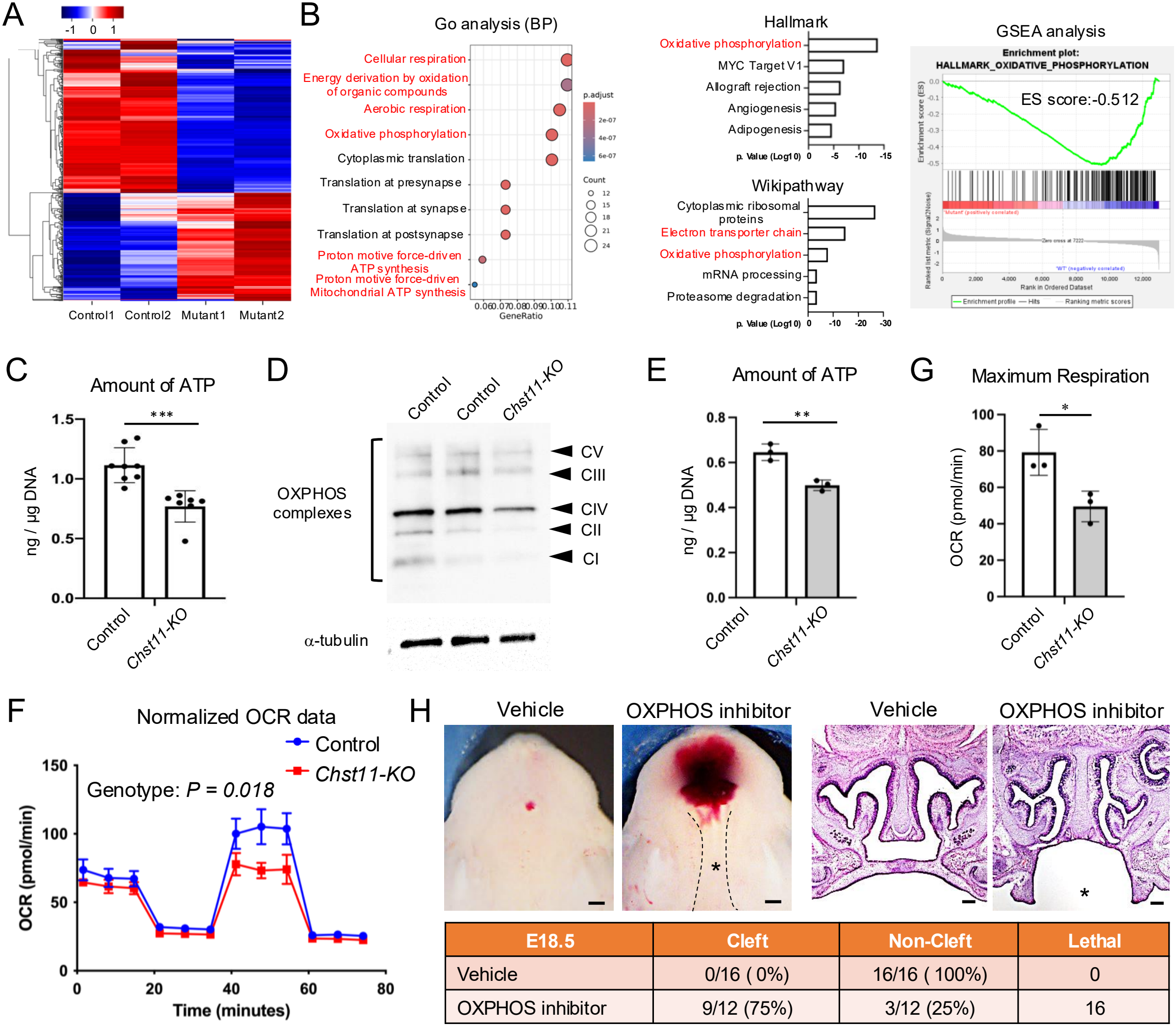
CHST11-dependent chondroitin 4-sulfation supports mitochondrial oxidative phosphorylation and ATP production during palatal development. **(A)** Heatmap showing hierarchical clustering of CAGE-derived gene-expression profiles from E14.0 palatal shelves of littermate control and *Chst11-KO* embryos. Two control– *Chst11-KO* littermate pairs obtained from two independent litters were analyzed (n = 2 embryos per genotype). Differential expression analysis using edgeR identified 594 candidate differentially expressed genes (246 upregulated and 348 downregulated) based on an absolute log2 fold change > 0.5 and a nominal *P value < 0.05*. **(B)** Functional enrichment analyses of CAGE-derived gene-expression data. Gene Ontology (GO) Biological Process, Hallmark, and WikiPathways enrichment analyses were performed separately for the 246 upregulated and 348 downregulated candidate genes. Mitochondrial energy metabolism-related processes and pathways, including cellular respiration, aerobic respiration, and oxidative phosphorylation, were significantly enriched among the downregulated genes. No significantly enriched GO terms, Hallmark, or WikiPathways were identified among the upregulated genes. Independent Gene Set Enrichment Analysis (GSEA), performed using the ranked gene-expression dataset, revealed negative enrichment of the HALLMARK_OXIDATIVE_PHOSPHORYLATION gene set in *Chst11-KO* palatal shelves. **(C)** ATP content measured in E14.0 palatal shelves from control and *Chst11-KO* embryos. ATP content was normalized to total DNA content. Data are presented as mean ± S.D. Each dot represents one biologically independent embryo. Statistical significance was determined using a two-tailed unpaired Welch’s *t*-test. *\*\*\*P < 0.001*. Control, n = 8 embryos; *Chst11-KO*, n = 7 embryos. **(D)** Immunoblot analysis of mitochondrial oxidative phosphorylation (OXPHOS) complexes (CI–CV) in palatal shelves from control and *Chst11-KO* embryos. α-Tubulin served as the loading control. Representative blots from three independent experiments are shown. **(E)** ATP content in primary palatal mesenchymal (PM) cells isolated from control and *Chst11-KO* embryos. ATP content was normalized to total DNA content. Data are presented as mean ± S.D. Each dot represents an independent PM cell preparation derived from one embryo (n = 3 embryos per genotype). Statistical significance was determined using a two-tailed unpaired Welch’s *t*-test. *\*\*P < 0.01.* **(F)** Seahorse extracellular flux analysis of oxygen consumption rate (OCR) in primary palatal mesenchymal (PM) cells. OCR was normalized to total DNA content. Normalized OCR traces are shown following sequential addition of oligomycin, FCCP, and rotenone/antimycin A. *Chst11*-deficient PM cells exhibited reduced oxygen consumption following FCCP stimulation. Data are presented as mean ± S.D from three independent PM cell preparations per genotype, each derived from a single embryo. Statistical analysis was performed using two-way repeated-measures ANOVA with the Geisser–Greenhouse correction for the main effect of time, followed by Šídák’s multiple-comparison test across all time points. A significant main effect of genotype was detected (F(1, 4) = 14.98, *P = 0.0180*), although no individual time-point comparisons reached statistical significance after correction for multiple comparisons. Representative data from three independent cell preparations are shown. **(G)** Quantification of maximal mitochondrial respiration calculated from the Seahorse extracellular flux analysis shown in Fig. 3F. Maximal mitochondrial respiration was significantly reduced in *Chst11*-deficient primary palatal mesenchymal cells. Data are presented as mean ± SD. Each dot represents an independent primary cell preparation derived from a single embryo (n = 3 per genotype). Statistical significance was determined using a two-tailed unpaired Welch’s t-test (*P = 0.0340*). \**P < 0.05*. **(H)** Effects of pharmacological inhibition of mitochondrial oxidative phosphorylation on palatal morphogenesis. Pregnant mice received the mitochondrial complex I inhibitor IACS-010759 (12.5 mg/kg) or vehicle by oral gavage at E12.5 and E13.5. Representative oral views and H&E-stained coronal sections of E16.5 embryos are shown. Scale bars, oral views = 500 μm, coronal sections = 200 μm. The table summarizes the incidence of cleft palate. Asterisks indicate cleft palate. These findings demonstrate that impaired oxidative phosphorylation is sufficient to disrupt palatal morphogenesis *in vivo*.

Unexpectedly, the transcriptional changes converged on pathways involved in mitochondrial energy metabolism. Gene Ontology (GO) Biological Process enrichment analysis of the 348 downregulated genes revealed significant enrichment of cellular respiration, aerobic respiration, energy derivation by oxidation of organic compounds, and oxidative phosphorylation (Fig. 3B). Hallmark and WikiPathways analyses similarly highlighted oxidative phosphorylation-related gene sets and pathways among the downregulated genes, whereas no significantly enriched terms or pathways were identified among the upregulated genes in these analyses. Consistently, complementary Gene Set Enrichment Analysis (GSEA) of the ranked expression dataset revealed negative enrichment of the HALLMARK_OXIDATIVE_PHOSPHORYLATION gene set in *Chst11-KO* palatal shelves (Fig. 3B). Together, these analyses identified mitochondrial oxidative phosphorylation as a prominent transcriptional pathway affected by *Chst11* deficiency.

This transcriptional signature was accompanied by evidence of impaired mitochondrial energy metabolism in developing palatal tissues. ATP content normalized to total DNA content was significantly reduced in *Chst11*-*KO* palatal shelves compared with littermate controls (Fig. 3C). Consistent with the transcriptomic findings, the protein levels of mitochondrial respiratory chain complexes were also markedly decreased in mutant palatal shelves (Fig. 3D), suggesting that *Chst11* deficiency compromises the mitochondrial machinery required for oxidative phosphorylation.

The metabolic defect was also evident in primary palatal mesenchymal (PM) cells derived from *Chst11*-*KO* embryos. These cells exhibited significantly reduced intracellular ATP levels compared with control PM cells (Fig. 3E). Metabolic dependency analysis further revealed reduced dependence of cellular ATP levels on oxidative phosphorylation, accompanied by increased dependence on glycolysis (Supplementary Fig. S6A). Consistent with these findings, Seahorse extracellular flux analysis revealed an overall reduction in oxygen consumption rate (OCR) in *Chst11*-deficient PM cells (main effect of genotype, *P = 0.0180*; Fig. 3F). Notably, maximal mitochondrial respiration was significantly reduced in *Chst11*-deficient PM cells (*P = 0.0340*; Fig. 3G). These findings indicate that impaired mitochondrial bioenergetics is retained in isolated *Chst11*-deficient palatal mesenchymal cells.

The functional importance of oxidative phosphorylation for palatal morphogenesis was further supported by pharmacological inhibition. Treatment with IACS-010759, an inhibitor of mitochondrial complex I, increased the incidence of cleft palate in wild-type embryos and further exacerbated the phenotype in *Chst11-KO* embryos (Fig. 3G). Importantly, inhibition of oxidative phosphorylation also disrupted palatal morphogenesis in isolated maxillary explants. Whereas 10 of 11 vehicle-treated explants achieved complete palatal fusion, none of the IACS-010759-treated explants completed fusion; 7 of 10 exhibited clefting, and 3 of 10 showed partial fusion (Supplementary Fig. S5B). These findings demonstrate that inhibition of mitochondrial respiration is sufficient to disrupt palatal morphogenesis in isolated maxillary tissues, independently of the presence of the tongue and mandible.

Collectively, these findings reveal an unexpected connection between Chst11-dependent extracellular matrix regulation and mitochondrial bioenergetics during palatal development. *Chst11* deficiency compromises mitochondrial respiratory capacity and ATP availability, while pharmacological inhibition of mitochondrial respiration reproduces aspects of the palatal phenotype. These results support an important functional role for mitochondrial energy metabolism in normal palatal morphogenesis.

### MA-5 treatment improves ATP availability and reduces cleft palate incidence in Chst11-deficient embryos

The mitochondrial dysfunction observed in *Chst11*-deficient palatal tissues raised the possibility that improving cellular energy availability could alleviate the associated developmental defects. Pregnant *Chst11* heterozygous females were therefore treated with Mitochonic acid 5 (MA-5), a small molecule reported to enhance mitochondrial ATP production, at E12.5 and E13.5, before palatal shelf elevation (Fig. 4A). Notably, MA-5 treatment reduced the observed incidence of cleft palate in *Chst11*-*KO* embryos from 30% (6/20 embryos) in the vehicle-treated group to 5% (1/20 embryos) in the MA-5-treated group (Fig. 4A and Supplementary Fig. S7). A generalized linear mixed-effects model accounting for litter membership supported a reduction in the odds of cleft palate following MA-5 treatment (odds ratio = 0.123, *P = 0.0298*; Supplementary Statistical Table). This improvement in palatal morphology was accompanied by increased mesenchymal proliferation and ATP availability. At E14.0, MA-5 treatment significantly increased the density of Ki67-positive mesenchymal cells in *Chst11*-*KO* palatal shelves, whereas no significant change was observed in control embryos (Fig. 4B). Two-way ANOVA revealed a significant interaction between genotype and MA-5 treatment (*P = 0.0238*), indicating that the proliferative response to MA-5 differed between control and *Chst11*-*KO* embryos. Similarly, MA-5 treatment significantly increased ATP levels in *Chst11*-KO palatal shelves, whereas the increase in control embryos did not reach statistical significance (Fig. 4C). A significant interaction between genotype and MA-5 treatment was also detected for ATP levels (*P = 0.0210*). Thus, both the metabolic and proliferative responses to MA-5 in developing palatal tissues differed according to genotype.

**Figure 4.**
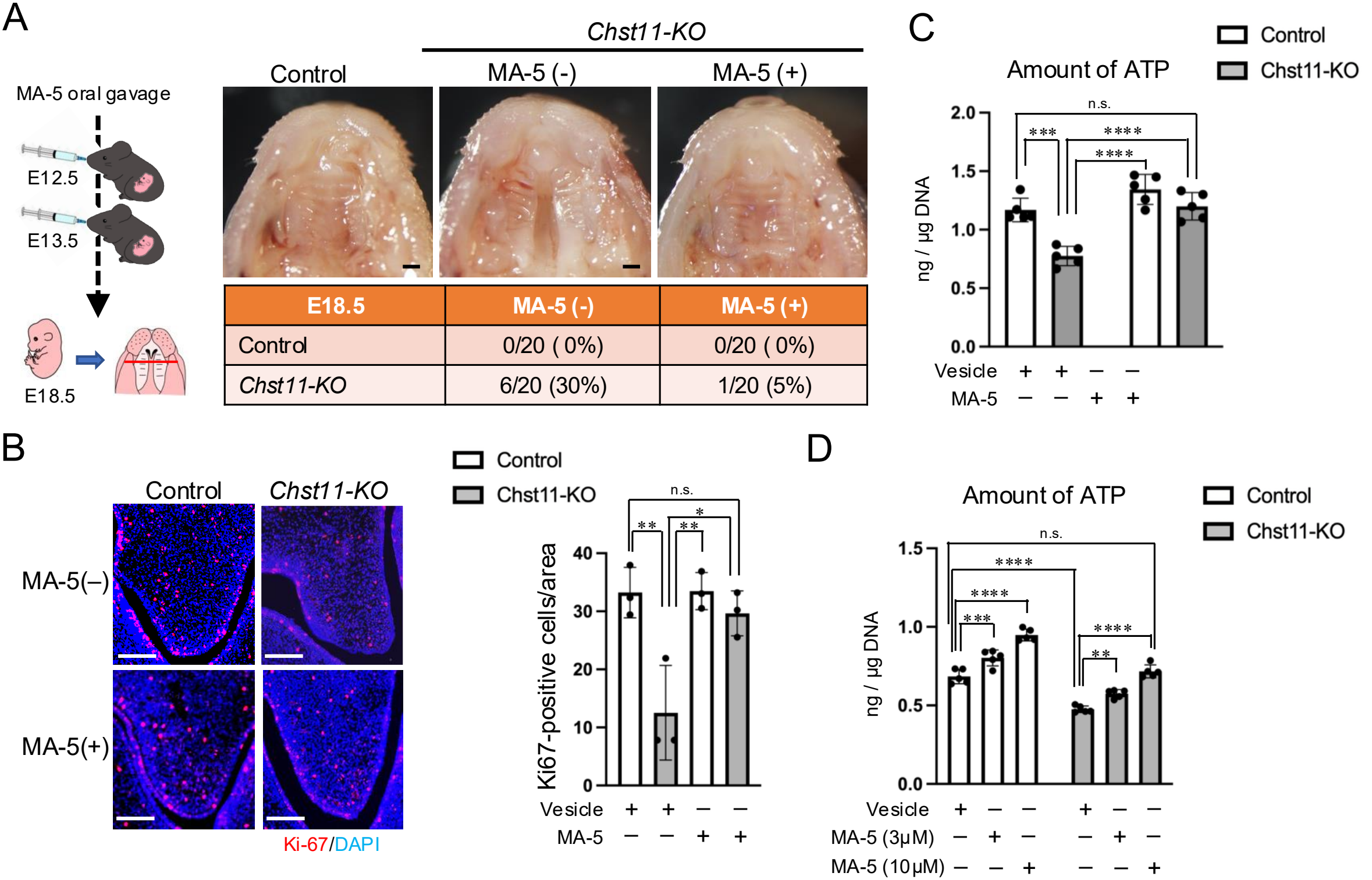
Pharmacological enhancement of ATP availability ameliorates palatal morphogenesis defects in *Chst11*-deficient embryos. **(A)** Experimental design for maternal administration of Mitochonic acid 5 (MA-5). Pregnant *Chst11* heterozygous females received MA-5 (0.05 mg per administration) by oral gavage at E12.5 and E13.5, and embryos were analyzed at E18.5. Representative oral views of the secondary palate are shown. Cleft palate was observed in 6 of 20 *Chst11-KO* embryos from 13 independent litters in the vehicle-treated group and in 1 of 20 *Chst11-KO* embryos from 12 independent litters in the MA-5-treated group. Statistical analysis of cleft palate incidence in *Chst11*-KO embryos was performed using a binomial generalized linear mixed-effects model with MA-5 treatment as a fixed effect and litter as a random intercept (likelihood-ratio χ²(1) = 4.723, *P = 0.0298*; odds ratio = 0.123, 95% CI = 0.0061–0.830). Additional statistical analyses are provided in the Supplementary Statistical Table. Numbers indicate the incidence of cleft palate in each genotype. Scale bars, 500 μm. **(B)** Representative immunofluorescence images of Ki67 staining and quantification of the number of Ki67-positive cells per unit area in the palatal mesenchyme of E14.0 control and *Chst11-KO* embryos following vehicle or MA-5 treatment. Nuclei were counterstained with DAPI. Scale bars, 200 μm. Data are presented as mean ± SD. Each dot represents one biologically independent embryo (n = 3 embryos per group). Statistical significance was determined using two-way ANOVA followed by Tukey’s multiple-comparison test. \**P < 0.05*, \*\**P < 0.01*; n.s., not significant. **(C)** ATP levels in E14.0 palatal shelves from control and *Chst11*-KO embryos following vehicle or MA-5 treatment. ATP content was normalized to total DNA content. Data are presented as mean ± SD. Each dot represents one biologically independent embryo (n = 5 per group). Statistical significance was determined using two-way ANOVA followed by Tukey’s multiple-comparison test. A significant interaction between genotype and MA-5 treatment was detected (*P = 0.0210*). \*\*\**P < 0.001*, \*\*\*\**P < 0.0001*; n.s., not significant. **(D)** ATP levels in primary palatal mesenchymal (PM) cells isolated from control and *Chst11-KO* embryos following treatment with vehicle or MA-5 (3 or 10 μM) for 6 h. Equal numbers of cells were seeded in each well before treatment. MA-5 increased ATP levels in both control and *Chst11*-deficient PM cells in a concentration-dependent manner. Data are presented as mean ± SD. Each dot represents an independent primary palatal mesenchymal cell preparation derived from a single embryo (n = 5 biological replicates per group). Statistical significance was determined using two-way ANOVA followed by Tukey’s multiple-comparison test. For (B–D), \**P* < 0.05, \*\**P* < 0.01, \*\*\**P* < 0.001, \*\*\*\**P* < 0.0001; n.s., not significant.

To determine whether the metabolic effects of MA-5 could also be reproduced at the cellular level, primary PM cells isolated from control and *Chst11*-*KO* embryos were treated with MA-5 (3 or 10 μM) for 4 h. MA-5 increased cellular ATP levels in a concentration-dependent manner in both control and *Chst11*-deficient PM cells (Fig. 4D). In cultured PM cells, no significant interaction between genotype and MA-5 concentration was detected (*P = 0.7673*). Notably, treatment with 10 μM MA-5 increased ATP levels in *Chst11*-deficient PM cells, with the resulting ATP levels not differing significantly from those in vehicle-treated control cells. These findings support an effect of MA-5 on ATP availability in palatal mesenchymal cells independently of systemic maternal influences.

Collectively, these findings demonstrate that MA-5 improves ATP availability in both developing palatal tissues and isolated palatal mesenchymal cells. Together with the accompanying improvement in mesenchymal proliferation and palatal morphogenesis *in vivo*, these results support a functional contribution of impaired mitochondrial bioenergetics to the developmental abnormalities associated with *Chst11* deficiency.

#### Reduced mTORC1 signaling is associated with mitochondrial dysfunction during palatogenesis

The metabolic defects associated with *Chst11* deficiency prompted us to investigate intracellular signaling pathways that regulate mitochondrial function. Given its established role in cellular growth and metabolism, mTORC1 was examined as a potential mediator of these defects. Immunoblot analysis revealed reduced phosphorylation of p70S6K at Thr389 in *Chst11-KO* palatal shelves compared with littermate controls (Fig. 5A). Consistently, immunostaining demonstrated decreased phosphorylation of ribosomal protein S6 at Ser240/244 in the palatal mesenchyme of *Chst11-KO* embryos (Fig. 5B). These findings indicate that *Chst11* deficiency is accompanied by attenuation of mTORC1 signaling during palatal development.

**Figure 5.**
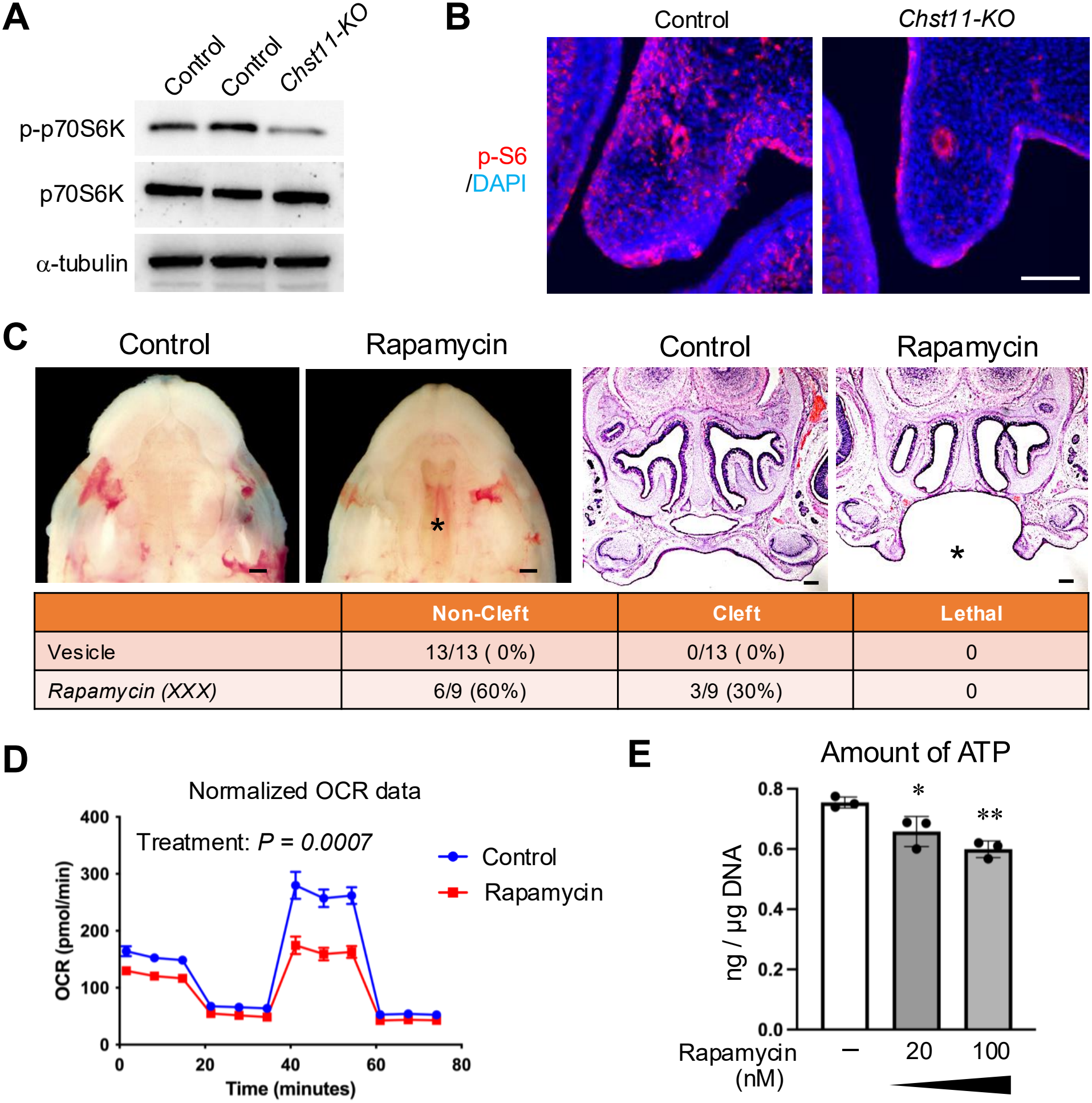
Reduced mTOR signaling is associated with impaired mitochondrial bioenergetics and defective palatal morphogenesis. **(A)** Immunoblot analysis of phosphorylated p70S6K (Thr389) and total p70S6K in E14.0 palatal shelves from littermate control and *Chst11-KO* embryos. The representative blot shows samples from two control embryos and one *Chst11-KO* embryo obtained from the same litter. α-Tubulin served as the loading control. Similar results were obtained in three independent experiments. **(B)** Immunofluorescence staining for phosphorylated ribosomal protein S6 (Ser240/244) in coronal sections of E14.0 palatal shelves. Reduced p-S6 immunoreactivity was observed in the palatal mesenchyme of *Chst11-KO* embryos, indicating attenuated mTORC1 signaling. Nuclei were counterstained with DAPI. Scale bar, 200 μm. Representative images from three biologically independent embryos are shown. **(C)** Effects of maternal rapamycin administration on palatal morphogenesis. Pregnant mice received intraperitoneal injections of rapamycin (5 mg/kg) or vehicle on embryonic days E12.5, E13.0, and E13.5. Embryos were collected at E16.5. Representative oral views of the secondary palate and H&E-stained coronal sections are shown. Cleft palate was observed in 0 of 13 vehicle-treated embryos and 3 of 9 rapamycin-treated embryos. The table summarizes the incidence of cleft palate in each treatment group. Asterisks indicate cleft palate. Scale bars, 500 μm (oral views) and 200 μm (coronal sections). **(D)** Seahorse extracellular flux analysis of oxygen consumption rate (OCR) in primary palatal mesenchymal (PM) cells treated with vehicle or rapamycin (20 nM) for 12 h. OCR was normalized to total DNA content. Normalized OCR traces are shown following sequential addition of oligomycin, FCCP, and rotenone/antimycin A. Rapamycin treatment reduced mitochondrial oxygen consumption following FCCP stimulation. Quantification of maximal respiration is shown in **Supplementary Fig. S8A**. Data are presented as mean ± SD (n = 3 biological replicates per group). Statistical analysis was performed using two-way repeated-measures ANOVA with the Geisser–Greenhouse correction for the main effect of time, followed by Šídák’s multiple-comparison test across all time points. A significant main effect of rapamycin treatment was detected (F(1, 4) = 89.90, *P = 0.0007*). Representative data from three independent cell preparations are shown. **(E)** ATP content measured in primary palatal mesenchymal cells following treatment with vehicle or rapamycin (20 or 100 nM). ATP content was normalized to total DNA content. Data are presented as mean ± SD. Each dot represents an independent primary palatal mesenchymal cell preparation derived from a single embryo (n = 3 per group). Statistical significance was determined using one-way ANOVA followed by Tukey’s multiple-comparison test. \**P < 0.05*, \*\**P < 0.01*.

The developmental significance of mTORC1 signaling was further supported by pharmacological inhibition *in vivo*. Maternal administration of rapamycin at E12.5, E13.0, and E13.5 resulted in cleft palate in 3 of 9 embryos examined at E16.5, whereas none of the 13 vehicle-treated embryos exhibited cleft palate (Fig. 5C). Histological examination further revealed defective palatal shelf elevation in rapamycin-exposed embryos.

The metabolic consequences of mTORC1 inhibition recapitulated key aspects of those observed following *Chst11* deficiency. In primary palatal mesenchymal cells, rapamycin reduced the overall OCR profile (main effect of treatment, *P = 0.0007*; Fig. 5D) and significantly decreased maximal mitochondrial respiration (P = 0.0023; Supplementary Fig. S8A). Consistent with the reduction in mitochondrial respiratory capacity, rapamycin treatment significantly reduced cellular ATP levels at both concentrations tested (20 and 100 nM) in primary palatal mesenchymal cells (Fig. 5E). These findings support a role for mTORC1 signaling in maintaining mitochondrial bioenergetics and cellular ATP availability during palatal development.

Collectively, these results identify attenuated mTORC1 signaling as a potential link between *Chst11* deficiency and impaired mitochondrial bioenergetics during palatal morphogenesis. The ability of rapamycin to reproduce aspects of both the metabolic and developmental phenotypes associated with *Chst11* deficiency suggests that mTORC1 signaling may contribute to the coordination of extracellular matrix regulation and cellular energy metabolism.

### BMP signaling and Chst11-dependent chondroitin sulfation form a positive regulatory circuit during palatal morphogenesis

The attenuation of mTORC1 signaling in *Chst11*-deficient palatal tissues prompted us to investigate upstream pathways linking extracellular matrix regulation to cellular bioenergetics. BMP signaling emerged as a candidate given its previously reported involvement in *Chst11* expression. BMP4 stimulation significantly increased *Chst11* expression in primary palatal mesenchymal cells, an effect suppressed by the BMP receptor inhibitor LDN-193189 (Supplementary Fig. S9). JASPAR-based motif analysis further identified multiple predicted SMAD5-binding sites within the upstream regulatory region of *Chst11* (Supplementary Fig. S10), suggesting a potential transcriptional link between BMP–SMAD signaling and *Chst11* expression. Notably, this regulatory relationship appeared to be reciprocal. *Chst11*-deficient palatal mesenchymal cells exhibited attenuated SMAD1/5/9 phosphorylation in response to BMP4 stimulation (Fig. 6A). Consistently, reduced SMAD1/5/9 phosphorylation was observed in the developing palatal mesenchyme of *Chst11-KO* embryos (Fig. 6B). Together, these findings support a reciprocal functional relationship in which BMP signaling promotes *Chst11* expression, while CHST11-dependent chondroitin sulfation contributes to the maintenance of BMP responsiveness.

**Figure 6.**
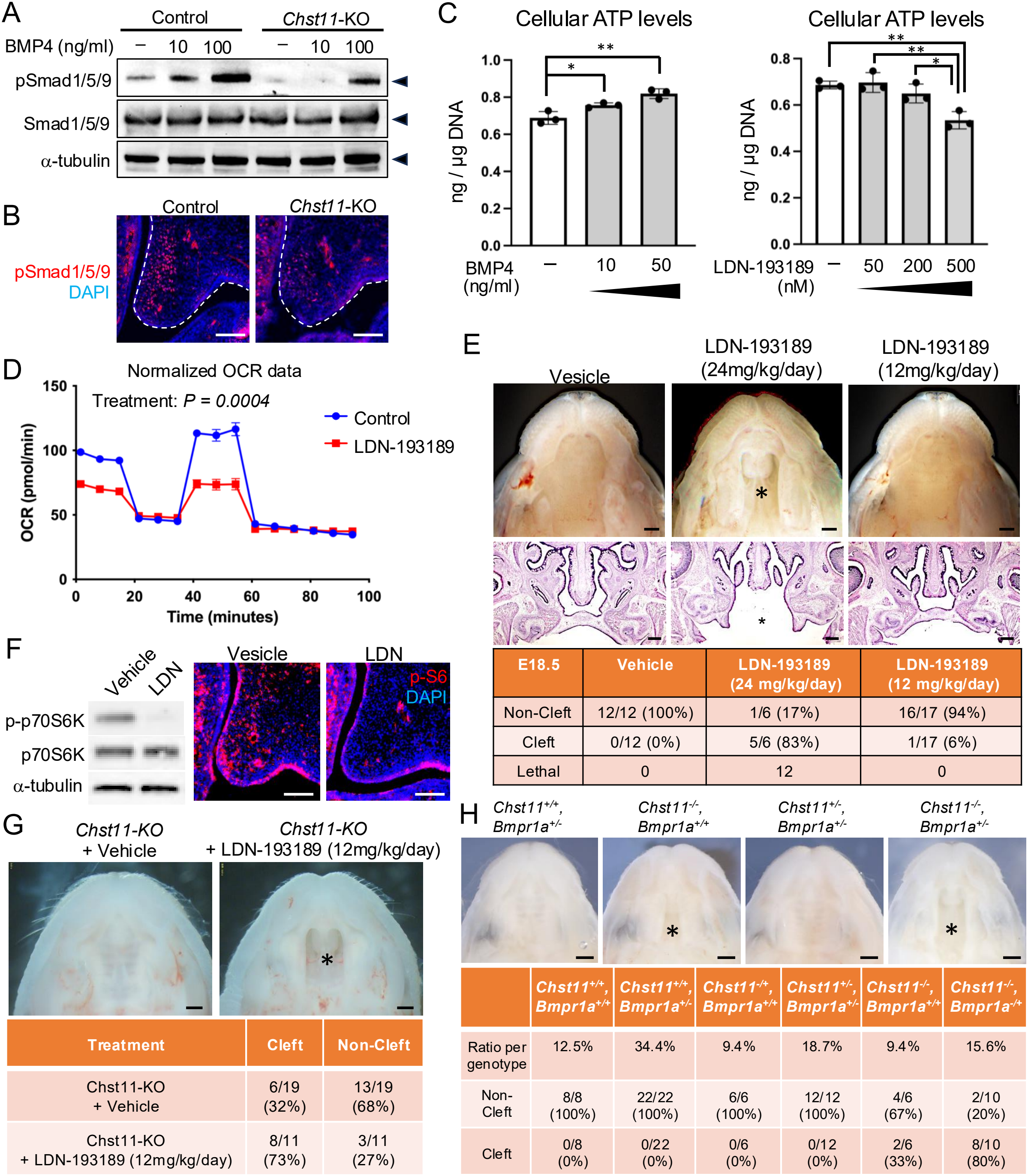
Reciprocal regulation between BMP signaling and CHST11-dependent chondroitin 4-sulfation is linked to mitochondrial bioenergetics during palatal morphogenesis. **(A)** Immunoblot analysis of phosphorylated SMAD1/5/9 following BMP4 stimulation in primary palatal mesenchymal (PM) cells isolated from control and *Chst11-KO* embryos. *Chst11*-deficient PM cells exhibited attenuated Smad1/5/9 phosphorylation despite identical BMP4 stimulation. Total SMAD1/5/9 levels were also examined, and α-tubulin served as the loading control. Representative blots from three independent experiments are shown. **(B)** Immunofluorescence staining for phosphorylated Smad1/5/9 in coronal sections of E14.0 palatal shelves. Reduced p-Smad1/5/9 immunoreactivity was observed in the palatal mesenchyme of *Chst11-KO* embryos. Nuclei were counterstained with DAPI. Scale bar, 200 μm. Representative images from at least three biologically independent embryos are shown. **(C)** ATP content in primary palatal mesenchymal cells following stimulation with recombinant BMP4 (10 or 50 ng/mL) (left) or inhibition of BMP signaling with LDN-193189 (50, 200, or 500 nM) (right). ATP content was normalized to total DNA content. Data are presented as mean ± SD. Each dot represents an independent primary palatal mesenchymal cell preparation derived from a single embryo (n = 3 per group). Statistical significance was determined using one-way ANOVA followed by Tukey’s multiple-comparison test. \**P < 0.05*, \*\**P < 0.01*. **(D)** Seahorse extracellular flux analysis of oxygen consumption rate (OCR) in primary PM cells following treatment with vehicle or LDN-193189 (100 nM) for 12 h. OCR was normalized to total DNA content. Normalized OCR traces are shown following sequential addition of oligomycin, FCCP, and rotenone/antimycin A. BMP inhibition reduced mitochondrial oxygen consumption following FCCP stimulation. Quantification of maximal respiration is shown in **Supplementary Fig. S8B**. Data are presented as mean ± SD (n = 3 biological replicates per group). Statistical analysis was performed using two-way repeated-measures ANOVA with the Geisser–Greenhouse correction for the main effect of time, followed by Šídák’s multiple-comparison test across all time points. A significant main effect of LDN-193189 treatment was detected (F(1, 4) = 113.1, *P = 0.0004*). Representative data from three independent cell preparations are shown. **(E)** Effects of pharmacological inhibition of BMP signaling on palatal morphogenesis *in vivo*. Pregnant mice received vehicle or LDN-193189 during palatal development. Representative oral views of the secondary palate (upper), H&E-stained coronal sections (middle), and the incidence of cleft palate (lower) are shown. Cleft palate was observed in 0 of 12 vehicle-treated embryos, 1 of 17 embryos exposed to low-dose LDN-193189, and 5 of 6 surviving embryos exposed to high-dose LDN-193189. Asterisks indicate cleft palate. Data are representative of at least three independent litters. Scale bar, oral views = 200 μm, coronal sections = 400 μm. **(F)** BMP inhibition attenuates mTORC1 signaling in the developing palate. Immunoblot analysis of phosphorylated p70 S6 kinase (p-p70S6K; Thr389) and total p70S6K in palatal tissues from embryos exposed to vehicle or LDN-193189 (24 mg/kg/day). α-Tubulin served as a loading control. Immunofluorescence staining for phosphorylated ribosomal protein S6 (p-S6; Ser240/244) in coronal sections of palatal shelves from embryos exposed to vehicle or LDN-193189. LDN-193189 treatment reduced both p70S6K phosphorylation and p-S6 immunoreactivity in the developing palatal shelves. Nuclei were counterstained with DAPI. Scale bars, 200 μm. Representative immunoblots and immunofluorescence images from three biologically independent samples per group are shown, with similar results obtained across all replicates. **(G)** Low-dose inhibition of BMP signaling enhances cleft palate penetrance in *Chst11-KO* embryos. Representative oral views of E18.5 embryos are shown together with the incidence of cleft palate following vehicle or low-dose LDN-193189 treatment. The asterisk indicates cleft palate. Scale bar, 500 μm. Cleft palate was observed in 32% (6/19) of vehicle-treated *Chst11*-KO embryos and 73% (8/11) of *Chst11*-KO embryos exposed to low-dose LDN-193189. **(H)** Genetic interaction between *Chst11* and *Bmpr1a* during palatal development. Representative oral views of *Chst11*^+/+^;*Bmpr1a*^+/+^ embryos, *Chst11*^−/−^;*Bmpr1a*^+/+^ embryos, *Chst11*^+/−^;*Bmpr1a*^+/−^ embryos and *Chst11*^−/−^;*Bmpr1a*^+/−^ embryos at E 18.5 are shown. Scale bar, 1 mm. The incidence of cleft palate in embryos carrying the indicated combinations of *Chst11* and *Bmpr1a* mutant alleles is summarized. Cleft palate was observed in 33% (2/6) of *Chst11*^−/−^;*Bmpr1a*^+/+^ embryos and 80% (8/10) of *Chst11*^−/−^;*Bmpr1a*^+/−^ embryos, whereas *Bmpr1a* heterozygosity did not induce cleft palate in *Chst11*^+/+^ or *Chst11*^+/−^ backgrounds. Embryos were obtained from eight independent litters. The higher observed incidence of cleft palate in *Chst11*^−/−^;*Bmpr1a*^+/−^ embryos is consistent with increased susceptibility to impaired BMP signaling in the context of *Chst11* deficiency.

This regulatory relationship was accompanied by a functional connection between BMP signaling and mitochondrial bioenergetics. BMP4 stimulation significantly increased cellular ATP levels at both concentrations tested (10 and 50 ng/mL), whereas inhibition of BMP signaling with LDN-193189 significantly reduced ATP levels at 500 nM (Fig. 6C). Consistent with these metabolic changes, LDN-193189 treatment reduced the overall OCR profile (main effect of treatment, *P = 0.0004*; Fig. 6D), with significant reductions in oxygen consumption during both the basal and FCCP-stimulated phases. Maximal mitochondrial respiration was also significantly decreased following LDN-193189 treatment (*P = 0.0018*; Supplementary Fig. S8B). Together, these complementary pharmacological findings support a role for BMP signaling in maintaining mitochondrial respiratory capacity and cellular ATP availability in palatal mesenchymal cells.

The developmental significance of BMP signaling was further demonstrated by pharmacological inhibition *in vivo*. Maternal administration of LDN-193189 at 24 mg/kg/day resulted in cleft palate in 5 of 6 surviving embryos, whereas only 1 of 17 surviving embryos developed cleft palate following treatment with 12 mg/kg/day, and none of the 12 vehicle-treated embryos exhibited cleft palate (Fig. 6E). The higher dose was also associated with substantial embryonic lethality, indicating broader developmental consequences of BMP inhibition.

To investigate whether BMP signaling contributes to the regulation of mTORC1 activity during palatal development, we examined the phosphorylation of p70S6K, a direct downstream target of mTORC1, and its downstream effector, ribosomal protein S6. Pharmacological inhibition of BMP signaling with LDN-193189 markedly reduced p70S6K phosphorylation without an apparent change in total p70S6K protein levels. Consistent with this observation, S6 phosphorylation was markedly reduced in the palatal mesenchyme of LDN-193189-treated embryos (Fig. 6F). Together, these findings indicate that BMP signaling contributes to the maintenance of mTORC1 signaling during palatal morphogenesis.

The functional interaction between BMP signaling and *Chst11* was further supported by both pharmacological and genetic approaches. Low-dose LDN-193189 treatment (12 mg/kg/day) was associated with a higher incidence of cleft palate in *Chst11*-*KO* embryos (8/11, 73%) than in vehicle-treated *Chst11*-*KO* embryos (6/19, 32%; Fig. 6G). Similarly, reducing *Bmpr1a* gene dosage in the *Chst11*-deficient background was associated with an increase in cleft palate incidence from 33% (2/6) in *Chst11*^−/−^;*Bmpr1a*^+/+^ embryos to 80% (8/10) in *Chst11*^−/−^;*Bmpr1a*^+/−^ embryos (Fig. 6H). In contrast, *Bmpr1a* heterozygosity was not associated with cleft palate in *Chst11*^+/+^ or *Chst11*^+/−^ backgrounds. Although the difference between the two *Chst11*−/− genotypes did not reach statistical significance, the convergence of these pharmacological and genetic findings supports the notion that CHST11 contributes to the robustness of BMP-dependent palatal morphogenesis.

The requirement for BMP signaling was also evident in isolated maxillary explants. Whereas 9 of 10 vehicle-treated explants completed palatal fusion, none of the LDN-193189-treated explants achieved complete fusion; 9 exhibited clefting, and 1 showed partial fusion (Supplementary Fig. S5C). These findings support a requirement for BMP signaling within developing maxillary–palatal tissues, independently of the presence of the tongue and mandible.

Collectively, these findings support a model in which BMP signaling and CHST11-dependent chondroitin 4-sulfation form a positive regulatory circuit during palatal morphogenesis. BMP signaling promotes *Chst11* expression, while CHST11-dependent extracellular matrix regulation sustains cellular responsiveness to BMP. This reciprocal relationship provides a functional link between extracellular matrix composition and mitochondrial bioenergetics, potentially involving mTORC1 signaling, and may thereby support the metabolic demands of palatal mesenchymal proliferation and shelf elevation.

## Discussion

The present study identifies CHST11-dependent chondroitin 4-sulfation as a previously unrecognized link between extracellular matrix composition and mitochondrial bioenergetics during palatal morphogenesis. Our findings indicate that CHST11-dependent chondroitin 4-sulfation contributes to the maintenance of BMP responsiveness, mitochondrial oxidative phosphorylation, and ATP availability, with mTORC1 signaling emerging as a potential mediator of this relationship. Pharmacological enhancement of mitochondrial function improved mesenchymal proliferation and ATP availability and was associated with a marked reduction in the observed incidence of cleft palate, whereas inhibition of oxidative phosphorylation disrupted palatal morphogenesis. Together, these findings reveal that extracellular matrix sulfation is not only contributes to tissue organization and developmental signaling but also helps establish the metabolic capacity required for tissue morphogenesis.

An important feature of the *Chst11*-deficient phenotype is the presence of abnormal palatal morphology even in embryos without overt clefting. *Chst11*-deficient embryos with fused palates exhibited an increased palatal height-to-width ratio, indicative of a high-arched palate, whereas overt cleft palate was observed in approximately 30% of mutant embryos. Notably delayed palatal shelf elevation occurred at a substantially higher frequency than overt cleft formation. These observations suggest that impaired shelf elevation represents an important developmental defect associated with *Chst11* deficiency and that a high-arched palate may reflect a less severe manifestation of compromised palatal morphogenesis. The incomplete penetrance of cleft palate may therefore reflect variation in the capacity of developing palatal tissues to compensate for reduced growth and delayed elevation. Although the mechanisms underlying this phenotypic variability remain unclear, these findings suggest that the developmental consequences of *Chst11* deficiency extend beyond overt cleft formation.

Previous studies have established important roles for CSPGs and CS biosynthesis in palatal and craniofacial development (Enomoto et al., 2010; Ibrahim et al., 2017; Ida-Yonemochi et al., 2018; Li et al., 2010; Tian et al., 2010; Watanabe et al., 1994). Whereas these studies primarily implicated individual CSPGs or overall CS biosynthesis, our findings highlight CHST11-dependent chondroitin 4-sulfation as an additional level of extracellular matrix regulation associated with developmental bioenergetics. Thus, the developmental functions of extracellular glycosaminoglycans may depend not only on their abundance and molecular composition but also on their specific biochemical modifications. This extends the functional significance of glycosaminoglycan sulfation beyond its established roles in tissue organization and extracellular signaling.

A central and unexpected finding of this study is that *Chst11* deficiency impaired mitochondrial respiratory capacity and reduced cellular ATP availability, accompanied by a greater relative contribution of glycolysis to cellular ATP production. Importantly, the metabolic abnormalities were evident in both developing palatal tissues and isolated palatal mesenchymal cells. The reduction in mitochondrial respiratory capacity and ATP levels following normalization to DNA content supports a metabolic defect that cannot be readily explained by reduced cell number alone. The increased glycolytic dependence may reflect a compensatory metabolic response to impaired mitochondrial function, although this response appears insufficient to maintain normal cellular ATP levels. Cellular metabolism is increasingly recognized as an active regulator of embryonic development, including craniofacial morphogenesis (Bhattacharya et al., 2020; Folmes et al., 2012; Shyh-Chang et al., 2013; Tippetts et al., 2023; Yang et al., 2024). Recent studies have also linked extracellular cues and ECM remodeling to mitochondrial homeostasis and metabolic plasticity (Urra et al., 2021; H. Zhang et al., 2024). Our findings connect these concepts by suggesting that the sulfation state of extracellular glycosaminoglycans contributes to the regulation of mitochondrial energy metabolism during embryonic morphogenesis.

The functional importance of this metabolic defect is supported by complementary pharmacological experiments. MA-5 treatment increased ATP availability, improved palatal mesenchymal proliferation, and was associated with a marked reduction in the observed incidence of cleft palate in *Chst11*-deficient embryos. Furthermore, direct application of MA-5 to isolated palatal mesenchymal cells increased ATP levels in both control and *Chst11*-deficient cells, supporting a cellular effect of MA-5 independently of systemic maternal influences. Conversely, inhibition of mitochondrial oxidative phosphorylation disrupted palatal morphogenesis in both embryos and isolated maxillary explants. Together, these findings support a functional contribution of impaired mitochondrial bioenergetics to the palatal phenotype, rather than metabolic dysfunction being solely a consequence of abnormal tissue development. Notably, the effects of MA-5 on both ATP availability and mesenchymal proliferation in developing palatal tissues were greater in *Chst11*-deficient embryos than in controls, as supported by significant genotype-by-treatment interactions. This coordinated metabolic and proliferative response raises the possibility that ATP availability becomes a limiting factor for mesenchymal proliferation under conditions of impaired mitochondrial bioenergetics and that enhancing ATP availability helps overcome this metabolic constraint. We therefore propose that rapidly growing embryonic tissues require sufficient metabolic capacity to meet transient increases in energetic demand and that extracellular matrix composition contributes to establishing this capacity. In the developing palate, disruption of Chst11-dependent extracellular matrix regulation may compromise this metabolic support, contributing to reduced mesenchymal proliferation and delayed palatal shelf elevation. Our findings further support reciprocal regulation between BMP signaling and CHST11-dependent chondroitin sulfation. Previous studies identified *Chst11* as a BMP-responsive gene and linked Chst11-dependent sulfation to BMP signaling during skeletal development (Klüppel et al., 2002; Klüppel et al., 2005). Consistent with the importance of BMP signaling in palatogenesis, *Bmp7*-deficient embryos exhibit delayed palatal shelf elevation and defective fusion (Kouskoura et al., 2013). In our study, BMP4 increased *Chst11* expression, and this induction was suppressed by BMP receptor inhibition. Predicted SMAD5-binding motifs were also identified within the upstream regulatory region of *Chst11*, although their functional relevance remains to be established. Conversely, *Chst11* deficiency attenuated BMP responsiveness in palatal mesenchymal cells. Reduction of *Bmpr1a* gene dosage in *Chst11*-deficient embryos was associated with a higher observed incidence of cleft palate. Although this difference did not reach statistical significance, the genetic observations, together with the increased cleft palate incidence following low-dose BMP inhibition, are consistent with increased susceptibility of *Chst11*-deficient embryos to reduced BMP signaling. These findings support a model of a positive regulatory circuit in which BMP signaling promotes *Chst11* expression while CHST11-dependent chondroitin 4-sulfation reinforces BMP responsiveness. Such reciprocal regulation may help sustain developmental signaling competence during the rapid growth and remodeling of the palatal shelves. Although the molecular basis of this reciprocal regulation remains unresolved, sulfated glycosaminoglycans can influence BMP ligand availability and ligand–receptor interactions in a sulfation-dependent manner (Hintze et al., 2014; Miyazaki et al., 2008), providing a plausible mechanism for this functional relationship.

Our data further suggest that mTORC1 signaling contributes to the metabolic consequences of this reciprocal relationship. mTORC1 is an established regulator of mitochondrial oxidative metabolism (Cunningham et al., 2007), and BMP signaling can activate mTORC1 in developmental contexts (Karner, Lee, & Long, 2017). In *Chst11*-deficient palatal tissues, mTORC1 signaling was attenuated, whereas pharmacological inhibition of mTORC1 reduced mitochondrial respiratory capacity and cellular ATP availability and disrupted palatal morphogenesis. Notably, BMP receptor inhibition also reduced the phosphorylation of p70S6K and its downstream target, ribosomal protein S6, in developing palatal tissues. Importantly, genetic disruption of *Chst11*, pharmacological inhibition of BMP signaling, and inhibition of mTORC1 all resulted in a significant reduction in maximal mitochondrial respiration. This convergence of metabolic phenotypes, together with the observed attenuation of mTORC1 signaling following *Chst11* deficiency and BMP inhibition, supports a model in which CHST11-dependent extracellular matrix regulation and BMP signaling contribute to the maintenance of mitochondrial bioenergetics, potentially through mTORC1 signaling. However, whether mTORC1 mediates the effects of BMP signaling on mitochondrial bioenergetics, or whether additional signaling pathways act in parallel, remains to be determined.

Although our study focuses on palatal development, its implications may extend more broadly to organogenesis. Developing tissues undergo rapid changes in proliferation, differentiation, migration, and tissue architecture that impose dynamic metabolic demands. Our findings raise the possibility that the extracellular environment not only provides structural and instructive signals for morphogenesis but also helps establish the metabolic capacity necessary for developing cells to respond to these signals. ECM–mitochondrial communication may therefore represent a broader mechanism through which developing tissues coordinate extracellular signaling with cellular bioenergetics during morphogenesis.

Several limitations should be considered. First, although neural crest-specific deletion of *Chst11* and *ex vivo* maxillary explant experiments support a role for *Chst11* within developing craniofacial tissues, contributions from altered extracellular matrix mechanics and broader craniofacial biomechanics cannot be excluded. Furthermore, the specific effects of reduced chondroitin 4-sulfation cannot yet be fully distinguished from broader changes in extracellular matrix composition caused by *Chst11* deficiency. Second, given the rapid changes in gene expression during palatal morphogenesis, littermate-matched comparisons were prioritized in the transcriptomic analysis to minimize variability associated with developmental timing and maternal environment. This approach limited the analysis to two independent control–*Chst11*-*KO* littermate pairs. Although the limited number of biological replicates warrants caution in interpreting individual differentially expressed genes, the metabolic abnormalities identified through this exploratory analysis were subsequently supported by multiple independent biochemical and functional assays. Third, the pharmacological experiments do not establish that the observed developmental effects are mediated exclusively through changes in mitochondrial ATP production. The statistical evidence for the reduction in cleft palate incidence following MA-5 treatment was sensitive to the analytical approach, and potential systemic effects of maternal treatment, particularly the substantial embryonic lethality associated with high-dose BMP inhibition, should be considered when interpreting the *in vivo* phenotypes. Finally, the molecular mechanisms linking CHST11-dependent chondroitin sulfation to BMP responsiveness and mTORC1 activity remain incompletely understood. Direct occupancy of the predicted *Chst11* regulatory elements by SMAD proteins and the extent to which mTORC1 mediates BMP-dependent metabolic regulation require further investigation.

Collectively, our findings identify CHST11-dependent chondroitin 4-sulfation as a link between extracellular matrix composition and mitochondrial bioenergetics during palatal morphogenesis. We propose that reciprocal regulation between BMP signaling and CHST11-dependent chondroitin sulfation contributes to the maintenance of mitochondrial respiratory capacity and ATP availability, potentially through mTORC1 signaling, thereby supporting palatal mesenchymal proliferation and shelf elevation (Fig. 7). This model provides a framework for understanding how extracellular matrix composition can coordinate developmental signaling with the energetic requirements of tissue morphogenesis. More broadly, this study highlights the biochemical composition of the extracellular matrix as a previously underappreciated determinant of the bioenergetic capacity required for embryonic morphogenesis.

**Figure 7.**
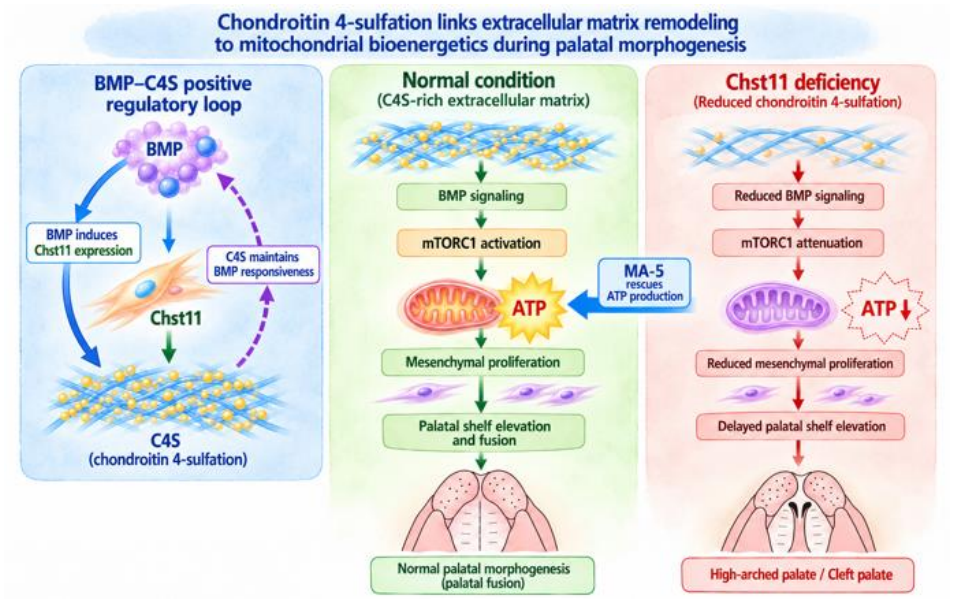
Proposed model illustrating how extracellular matrix sulfation coordinates developmental signaling and mitochondrial bioenergetics during palatal morphogenesis. Under physiological conditions, BMP signaling induces *Chst11* expression, promoting chondroitin 4-sulfation (C4S) within the extracellular matrix. C4S, in turn, supports cellular responsiveness to BMP signaling, potentially establishing a positive regulatory circuit that maintains developmental signaling competence. This circuit is proposed to support mitochondrial oxidative phosphorylation and ATP availability, potentially through mTORC1 signaling, thereby meeting the energetic demands of palatal mesenchymal proliferation and shelf growth. In *Chst11*-deficient embryos, disruption of extracellular matrix sulfation attenuates BMP and mTORC1 signaling, impairs mitochondrial bioenergetics, and reduces ATP availability, contributing to reduced mesenchymal proliferation, delayed palatal shelf elevation, and defective palatal morphogenesis, including high-arched palate and cleft palate. This model highlights extracellular matrix sulfation as a mechanism linking the biochemical composition of the extracellular matrix to developmental signaling and cellular bioenergetic capacity during tissue morphogenesis.

## Data availability

All data supporting the findings of this study are available within the paper and its Supplementary Information files. Sequencing data have been deposited in the ZENDO database (https://zenodo.org/records/18216796) and publicly available. All numerical source data underlying the graphs and charts in the main and supplementary figures have been included as Supplementary Data files. Any additional raw data or analysis files generated during this study are available from the corresponding author upon reasonable request.

## Acknowledgments

We thank Yuki Okamoto, Gion Satomi, Chizumi Yamamoto, Mayumi Yoshimoto for the excellent care and maintenance of our mouse colony and for valuable assistance in the histological, molecular, and protein work.

## Author Contributions

M. Yokoyama, contributed to data acquisition, analysis, and interpretation, drafted the manuscript; T. Inubushi, contributed to conception and design, data acquisition, analysis, and interpretation, drafted and critically revised the manuscript; Shamma Hisham, contributed to data acquisition, analysis, and interpretation, critically revised the manuscript. W. Deyang contributed to data acquisition, and analysis, critically revised the manuscript; H. Y. Yoshida and Y. Shiraishi, contributed to interpretation, critically revised the manuscript. H. Kurosaka, P. Trainor critically revised the manuscript; T. Yamashiro contributed to data conception and design, critically revised the manuscript. All authors gave final approval and agreed to be accountable for all aspects of the work.

## Materials and Methods

### Animals

Wild-type C57BL/6J mice were obtained from Japan SLC (Shizuoka, Japan). *Chst11* knockout and conditional *Chst11* mutant mice carrying a targeted allele with deletion of exon 2 were obtained from the European Conditional Mouse Mutagenesis Program (EUCOMM). Homozygous *Chst11* knockout embryos (*Chst11-KO*) and control littermates were collected at the indicated embryonic stages. To investigate the tissue-specific requirement for *Chst11* during palatal development, Wild-type C57BL/6J mice were obtained from Japan SLC (Shizuoka, Japan). Mice carrying the *Chst11* knockout-first allele (*Chst11^tm1a(KOMP)Wtsi^*; MGI:4363643; IKMC project ID: 29028) were obtained from the International Knockout Mouse Consortium (IKMC) resource (Skarnes et al., 2011). Mice homozygous for the tm1a allele were used as conventional *Chst11* knockout mice (hereafter referred to as *Chst11*-*KO*). To generate the conditional *Chst11 allele* (tm1c, hereafter referred to as *Chst11 floxed* allele), mice carrying the tm1a allele were crossed with FLP recombinase-expressing mice to remove the FRT-flanked LacZ reporter and neomycin selection cassette, leaving exon 2 flanked by loxP sites. Homozygous *Chst11*-*KO* embryos and control littermates were collected at the indicated embryonic stages.

To investigate the tissue-specific requirement for *Chst11* during palatal development, mice carrying the floxed *Chst11* allele were crossed with K14-Cre transgenic mice (Dassule, Lewis, Bei, Maas, & McMahon, 2000) (The Jackson Laboratory, Bar Harbor, ME, USA) or Wnt1-Cre transgenic mice, kindly provided by Professor Sachiko Iseki (Tokyo Medical and Dental University, Tokyo, Japan), to generate conditional knockout mice lacking *Chst11 in* epithelial or neural crest-derived tissues, respectively.

To investigate the genetic interaction between *Chst11* and BMP signaling, *Bmpr1a* mutant mice were generated using CRISPR/Cas9-mediated genome editing, as described below, and crossed with *Chst11* mutant mice to generate embryos carrying different combinations of *Chst11* and *Bmpr1a* mutant alleles.

Mice were maintained under a 12-h light/12-h dark cycle at a temperature of 22 ± 2 °C and a relative humidity of 40–60%, with free access to food and water. For timed pregnancies, female mice were housed with males overnight, and vaginal plugs were examined at 08:30 the following morning. The day on which a vaginal plug was detected was designated embryonic day (E) 0.5. Embryos were collected at E13.5, E14.0, E14.5, E15.5, E16.5, or E18.5, as indicated for each experiment. Embryonic sex was not determined, and embryos were analyzed irrespective of sex. All animal experiments were approved by the Institutional Animal Care and Use Committee and the Recombinant DNA Experiment Safety Committee of Osaka University (animal experiment approval no. 29-012-0 and 08-001-0; recombinant DNA experiment approval no. 4450) and were performed in accordance with institutional guidelines.

Generation of the *Bmpr1a* mutant allele

Bmpr1a mutant mice were generated using CRISPR/Cas9-mediated genome editing of mouse embryos by the Technique for Animal Knockout System by Electroporation (TAKE), as previously described (Inubushi et al., 2022). Recombinant Cas9 protein, crRNA, and tracrRNA were obtained from Integrated DNA Technologies. A single-stranded oligodeoxynucleotide (ssODN) containing homology arms was designed to introduce an insertion near the translation initiation site of Bmpr1a, with the aim of disrupting the coding sequence. The resulting mutant mice were crossed with *Chst11* mutant mice for genetic interaction analysis.

### Genotyping

Genotyping of the *Chst11* mutant, *Chst11 floxed*, *K14-Cre*, and *Wnt1-Cre* alleles was performed by PCR using allele-specific primers. Primer sequences were as follows: *Chst11* wild-type allele, forward 5′-CTTGGTGGCACTGGCATAAC-3′ and reverse 5′- ACTGACACACGACGGGACAC-3′; *Chst11* mutant allele, reverse 5′- ACATCGGGCAAATAATATCG-3′; *Chst11 floxed* allele, forward 5′- CTTGGTGGCACTGGCATAAC-3′ and reverse 5′-ACTGACACACGACGGGACAC-3′; *Cre* transgene, forward 5′-CTCTGGTGTAGCTGATGATC-3′ and reverse 5′- TAATCGCCATCTTCCAGCAG-3′. Genotyping of the *Bmpr1a* mutant allele was performed using three primers: Primer-L, 5′-GGTGATGTTATCCAGGAATCTGC-3′; Primer-M, 5′- ATGATCATCTTCTCCAGCTGCT-3′; and Primer-R, 5′-AAGTAGCTAGCTGAGTGGTACT-3′.

### Three-dimensional analysis of craniofacial morphology

For three-dimensional analysis of craniofacial morphology, E18.5 control and *Chst11-KO* embryos were subjected to contrast-enhanced micro-computed tomography (micro-CT). Embryos were fixed in 100% ethanol for 24 h at 4 °C and subsequently delipidated in 25% xylene/75% ethanol for 4 days. Samples were sequentially rehydrated through 100%, 90%, 80%, and 70% ethanol and stained with 1% phosphotungstic acid in 70% ethanol for 7 days. Micro-CT images were acquired using a CosmoScan GX system (Rigaku, Tokyo, Japan) at a tube voltage of 90 kV and tube current of 160 μA. Images were acquired at a slice thickness of 10 μm and pixel size of 20 × 20 μm. Three-dimensional reconstruction and morphometric analyses were performed using VGSTUDIO MAX software (Volume Graphics, Heidelberg, Germany).

The anterior–posterior and transverse dimensions of the maxilla and mandible were measured using anatomically defined landmarks as shown in Fig. 1. To quantify palatal morphology, the palatal arch height-to-width ratio was measured on coronal micro-CT sections using a method modified from the previous report (Conley et al., 2016). Only embryos with a completely fused secondary palate were included in this morphometric analysis. The coronal plane containing the highest point of the palatal vault was identified for each embryo. Palatal width was defined as the linear distance between the bilateral bases of the palatal shelves, whereas palatal height was defined as the perpendicular distance from this baseline to the highest point of the palatal vault. The ratio of palatal height to palatal width was calculated and used as an index of palatal arch morphology (Fig. 1C).

Mouth width and tongue height were quantified according to a previously described method with minor modifications (Paronett et al., 2023). Measurements were performed on anatomically matched anterior coronal sections. Mouth width was defined as the distance between the bilateral bases of the palatal shelves, whereas tongue height was defined as the vertical distance from the base of the tongue to the dorsal surface of the tongue (Supplementary Fig. S2).

### Skeletal staining

Whole-mount skeletal staining was performed using Alcian Blue and Alizarin Red S. E18.5 embryos were euthanized, and the skin and internal organs were removed. Specimens were fixed in 100% ethanol for 24 h at 4 °C and stained for 24 h in Alcian Blue solution containing 7.5 mg Alcian Blue 8GX, 10 ml acetic acid, and 40 ml 95% ethanol. After two washes with 95% ethanol, soft tissues were cleared overnight in 2% potassium hydroxide (KOH). Mineralized tissues were subsequently stained overnight in Alizarin Red S solution containing 7.5 mg Alizarin Red S in 100 ml 1% KOH. Specimens were cleared in 20% glycerol/1% KOH for 1–3 days, transferred to 50% glycerol/1% KOH overnight, and stored in 100% glycerol. Stained specimens were examined using an SZ6045TR-CVT stereomicroscope (Olympus, Tokyo, Japan).

### Whole-mount and section in situ hybridization

Digoxigenin (DIG)-labeled antisense RNA probes were generated using the DIG RNA Labeling Kit (Roche, Basel, Switzerland) according to the manufacturer’s instructions. Templates for *Chst11* probes were generated from cDNA fragments obtained from the Allen Institute for Brain Science and amplified by PCR using primers containing T7 or SP6 promoter sequences. The *Bmp4* probe was previously described (Sarper *et al*., 2018). After hybridization, DIG-labeled probes were detected using alkaline phosphatase-conjugated anti-DIG Fab fragments (Roche). At least three embryos of each genotype were used for each analysis. For section in situ hybridization, 10 μm sections were prepared and processed as described above. Samples were mounted using Mount-Quick Aqueous mounting medium (Daido Sangyo, Gunma, Japan) and imaged using a BX51 light microscope (Olympus).

### Histological analysis

Embryos were fixed in 4% paraformaldehyde (PFA) in 0.1 M phosphate-buffered saline (PBS; pH 7.4) for 24 h at 4 °C. Fixed samples were cryoprotected sequentially in 10%, 20%, and 30% sucrose in 0.1 M PBS and embedded in Tissue-Tek O.C.T. Compound (Sakura Finetek Japan, Tokyo, Japan). Embedded samples were stored at −80 °C until sectioning. Serial coronal sections were prepared at a thickness of 25 μm using a CM1950 cryostat (Leica Microsystems, Wetzlar, Germany). For hematoxylin and eosin staining, sections were air-dried for 2 h, washed with PBS, and stained with hematoxylin (Muto Pure Chemicals, Tokyo, Japan) for 3 min. After washing under running water for 10 min, sections were stained with Pure Eosin (Muto Pure Chemicals) for 7 min, dehydrated through graded ethanol, cleared with Lemosol (FUJIFILM Wako Pure Chemical Corporation, Osaka, Japan), and mounted using MGK-S mounting medium (Matsunami Glass, Osaka, Japan). Images were acquired using a BX51 light microscope (Olympus). Palatal shelf elevation was assessed on serial coronal sections at E14.5. Embryos were classified as having completed palatal shelf elevation when both palatal shelves were positioned horizontally above the dorsal surface of the tongue.

### EdU incorporation assay

Cell proliferation in the developing palatal shelves was assessed using the Click-iT EdU assay (Thermo Fisher Scientific, Waltham, MA, USA). Pregnant mice were intraperitoneally injected with EdU at a dose of 10 mg/kg body weight 5h before embryo collection. Embryos were collected at E14.0, fixed, cryoprotected, embedded, and sectioned as described above. EdU incorporation was detected according to the manufacturer’s instructions. Nuclei were counterstained with DAPI, and sections were mounted using Dako Fluorescence Mounting Medium (Agilent Technologies, Santa Clara, CA, USA). Fluorescence images were acquired using a BZ-X700 fluorescence microscope (Keyence, Osaka, Japan). Representative images were obtained from the anterior, middle, and posterior regions of the palatal shelves. For quantitative analysis, EdU-positive and total DAPI-positive mesenchymal cells were counted in anatomically matched sections of the middle region of the palatal shelves. The EdU labeling index was calculated as the percentage of EdU-positive cells among total DAPI-positive mesenchymal cells. Five sections per embryo and three embryos per genotype from independent litters were analyzed. The measurements from each embryo were combined to obtain a single biological replicate for statistical analysis.

### TUNEL assay

Apoptotic cells in the developing palatal shelves were detected using the ApopTag Fluorescein In Situ Apoptosis Detection Kit (Sigma-Aldrich, St. Louis, MO, USA). Cryosections from E14.0 embryos were processed according to the manufacturer’s instructions. Nuclei were counterstained with DAPI, and sections were mounted using Dako Fluorescence Mounting Medium. Images were acquired using a BZ-X700 fluorescence microscope (Keyence). TUNEL-positive cells were quantified in anatomically matched regions of the palatal mesenchyme. The density of TUNEL-positive cells was calculated by normalizing the number of TUNEL-positive cells to the mesenchymal tissue area. Three biologically independent embryos per genotype were analyzed.

### Ex vivo palatal explant culture

To determine whether the palatal phenotype occurred independently of surrounding craniofacial structures, maxillary explant specimens were microdissected to be free of the mandible, tongue, and brain tissues from E14.0 control and *Chst11-KO* embryos, with the mandible, tongue, and brain removed. Explants were placed in a glass vial with 2.25 ml Dulbecco’s modified Eagle’s medium/Nutrient Mixture F-12 (Sigma-Aldrich) and 0.75 ml BGJb medium (Life Technologies) and cultured for 24 h at 37 °C in an atmosphere containing 5% CO₂ using a rotary culture system. After culture, the explants were fixed in 4% paraformaldehyde, subjected to whole-mount DAPI staining, and imaged by fluorescence microscopy.

### Isolation and culture of primary palatal mesenchymal cells

Primary palatal mesenchymal (PM) cells were isolated from E14.0 control and *Chst11-KO* embryos. After embryo collection, the maxillary region was dissected under an SZX16 stereomicroscope (Olympus), and the brain, tongue, and mandible were removed. Palatal shelf tissues were carefully isolated and incubated with 2 mg/ml type II collagenase (Sigma-Aldrich, St. Louis, MO, USA) for 30 min at 37 °C. Following enzymatic digestion, the cell suspension was passed through a 40-μm cell strainer to remove undigested tissue and obtain a single-cell suspension. Cells were cultured in high-glucose Dulbecco’s modified Eagle’s medium (DMEM) without L-glutamine and sodium pyruvate (Nacalai Tesque, Kyoto, Japan), supplemented with 10% fetal bovine serum, at 37 °C in a humidified atmosphere containing 5% CO₂. Cells at passage 5 were used for experiments. Each primary PM cell preparation was established from palatal shelf tissues obtained from a single embryo. Cell preparations derived from different embryos were considered biological replicates.

#### Cap analysis of gene expression (CAGE) and pathway analysis

Total RNA was extracted from palatal shelf tissues of E14.0 control and *Chst11-KO* embryos using the RNeasy Mini Kit (Qiagen, Hilden, Germany) according to the manufacturer’s instructions. To minimize developmental-stage variability during the rapid progression of palatal morphogenesis, littermate-matched control and *Chst11-KO* embryos were used for transcriptomic comparisons. Two control– *Chst11-KO* littermate pairs obtained from two independent litters were analyzed (n = 2 embryos per genotype). Each biological replicate consisted of palatal shelf tissue obtained from a single embryo, and each litter contributed one matched pair. CAGE library preparation, sequencing, and primary data processing were performed by DNAFORM (Yokohama, Japan). CAGE libraries were sequenced on an Illumina sequencing platform, and sequencing data were provided as FASTQ files. Read quality was assessed using FastQC. Sequencing reads were mapped to the mouse reference genome (GRCm38/mm10) using BWA and HISAT2 as implemented in the DNAFORM CAGE analysis pipeline. CAGE-defined transcription start site (CTSS) profiles and transcription start site (TSS) clusters were analyzed using the CAGEr package (Haberle et al., 2015). Expression levels of individual TSS clusters and annotated genes were normalized as counts per million (CPM). Gene-level expression values were obtained from CAGE-defined TSS clusters using the corresponding mouse genome annotation. Differential gene expression analysis was performed using the edgeR package after filtering lowly expressed genes with the filterByExpr() function. A total of 594 genes exhibiting an absolute log2 fold change > 0.5 and a nominal P value < 0.05 were selected as candidate differentially expressed genes for downstream exploratory analyses. Hierarchical clustering and visualization of gene-expression profiles were performed using the output generated by the DNAFORM analysis pipeline. Functional enrichment analysis was performed using OlvTools (BxINFO LLC, Japan), as previously described (Yoshida et al., 2024). Genes exhibiting increased expression (n = 246) and decreased expression (n = 348) in *Chst11-KO* palatal shelves, defined by an absolute log2 fold change > 0.5 and a nominal P value < 0.05, were analyzed separately. Gene Ontology (GO) Biological Process, Hallmark, and WikiPathways enrichment analyses were performed using gene sets obtained from the Molecular Signatures Database (MSigDB). Statistical significance and correction for multiple testing were determined using the settings implemented in OlvTools. Gene Set Enrichment Analysis (GSEA) was performed independently using GSEA software (Broad Institute) with gene sets obtained from MSigDB. GSEA was performed using the ranked gene-expression dataset without applying the differential expression cutoff. Genes were ranked using the signal-to-noise metric, and statistical significance was assessed using gene-set permutation with 1,000 permutations. Enrichment was evaluated based on enrichment scores (ES), normalized enrichment scores (NES), nominal P values, and false discovery rate (FDR) q values. Gene sets with an FDR q value < 0.05 were considered significantly enriched. When nominal *P* values or FDR *q* values were reported as 0 by the GSEA software, they were reported as < 0.001. CAGE sequencing data have been deposited in the Zenodo database and will be publicly available upon publication.

### ATP measurement in palatal shelf tissue

ATP content was measured in palatal shelf tissues dissected from E14.0 control and *Chst11-KO* embryos using the ATP Assay Kit-Luminescence (Dojindo Laboratories, Kumamoto, Japan) according to the manufacturer’s instructions. Immediately after dissection, palatal shelf tissues were disrupted and dissolved in KOH solution, then neutralized with KH₂PO₄ solution. Luminescence was measured using a GloMax luminometer (Promega, Madison, WI, USA). ATP content was calculated from a calibration curve. For MA-5-treated embryos, ATP content was measured using the same procedure at E14.0. ATP levels were determined using a standard curve generated with ATP standards. ATP measurements in palatal shelves from vehicle- and MA-5-treated embryos were performed using the same procedure in a separate experiment. ATP content was normalized to the total DNA content of each sample.

### Measurement of cellular ATP levels and metabolic ATP dependency

Total cellular ATP levels and the dependence of cellular ATP levels on oxidative phosphorylation and glycolysis were assessed using the Glycolysis/OXPHOS Assay Kit (Cat. No. G270, Dojindo Laboratories, Kumamoto, Japan). Primary PM cells were seeded at 5,000 cells per well in 96-well plates and cultured for 48 h before analysis. Cells were treated with oligomycin (1.25 μM) and/or 2-deoxy-D-glucose (2-DG; 22.5 mM) for 5 h at 37 °C under 5% CO₂ to inhibit mitochondrial ATP synthase and glycolysis, respectively. ATP working solution (100 μL) was added to each well of a 96-well white microplate. The plate was shaken for 2 min using a Varioskan LUX microplate reader (Thermo Fisher Scientific) and incubated at 25 °C for 10 min before luminescence measurement. Metabolic ATP dependency was evaluated from changes in cellular ATP levels following inhibitor treatment relative to untreated cells. For pharmacological experiments, cells were treated with MA-5, BMP4, LDN-193189, rapamycin, or vehicle at the concentrations and for the durations described below. ATP content was determined using a standard curve generated with ATP standards and normalized to the total DNA content of each sample.

### Measurement of oxygen consumption rate

Mitochondrial respiration was assessed by measuring the oxygen consumption rate (OCR) using a Seahorse XF HS Mini Extracellular Flux Analyzer (Agilent Technologies, Santa Clara, CA, USA). Primary palatal mesenchymal cells were seeded into Seahorse XF HS Mini cell culture microplates at 5000 cells per well and cultured for 24 h before analysis. On the day of the assay, the culture medium was replaced with Seahorse XF assay medium supplemented with 10 mM glucose, 2 mM L-glutamine, and 1 mM sodium pyruvate. Cells were equilibrated for approximately 60 min at 37 °C in a non-CO₂ incubator.

OCR was measured using the Seahorse XF Cell Mito Stress Test according to the manufacturer’s instructions. Following measurement of basal OCR, oligomycin, FCCP, and rotenone/antimycin A were sequentially injected at final concentrations of 1.5 μM, 0.5 μM, and 0.5 μM each, respectively. OCR values were recorded over time and normalized to total DNA amount per well. Maximal respiration was calculated by subtracting non-mitochondrial respiration measured after rotenone/antimycin A injection from the maximum OCR measured after FCCP injection. OCR profiles and mitochondrial respiratory parameters were analyzed using Seahorse Wave Pro software (version 10.1.0.1). For pharmacological experiments, primary palatal mesenchymal cells were treated with LDN-193189 at 100 nM or Rapamycin at 20 nM for 12 h before OCR measurement.

OCR profiles were analyzed using two-way repeated-measures ANOVA, with genotype or treatment as the between-subjects factor and time as the within-subjects factor. Sphericity was not assumed, and the Geisser–Greenhouse correction was applied to the main effect of time. Šídák’s multiple-comparison test was used to compare groups at individual time points, with all time-point comparisons treated as a single family. Maximal mitochondrial respiration was compared using two-tailed unpaired Welch’s t-tests.

### Pharmacological rescue and inhibition experiments in pregnant mice

To enhance mitochondrial ATP production during palatal development, pregnant *Chst11* heterozygous females were administered Mitochonic acid 5 (MA-5; Cat number: SML3166, Sigma-Aldrich) beginning at E12.5, before palatal shelf elevation. MA-5 was dissolved in DMSO and administered by oral gavage at 0.05 mg per administration on E12.5 and E13.5. Control animals received an equivalent volume of vehicle. Embryos were collected at E14.0 for Ki67 immunostaining and ATP measurement. Cleft palate incidence was determined at E18.5.

To inhibit mitochondrial oxidative phosphorylation *in vivo*, pregnant mice were treated with IACS-010759 (Selleck Chemicals, Houston, TX, USA; Cat. No. S8731). IACS-010759 was dissolved in dimethyl sulfoxide (DMSO) and diluted with corn oil for administration. The compound was administered by oral gavage at 12.5 mg/kg (200 μL per mouse) on embryonic days E12.5 and 13.5. Embryos were collected at E16.5, and the incidence of cleft palate was assessed by gross examination of palatal shelf fusion.

To inhibit mTORC1 signaling during palatal development, pregnant mice were administered rapamycin (Selleck Chemicals, Houston, TX, USA; Cat. No. S1039). Rapamycin was dissolved in dimethyl sulfoxide (DMSO) and diluted with physiological saline for administration. The compound was administered by intraperitoneal injection at 5 mg/kg (200 μL per mouse) on embryonic days (E) 12.5, 13.0, and 13.5. Embryos were collected at E16.5, and the incidence of cleft palate was assessed by gross examination of palatal shelf fusion.

To inhibit BMP signaling during palatal development, pregnant mice were administered LDN-193189 2HCl (Selleck Chemicals, Houston, TX, USA; Cat. No. S7507). LDN-193189 was dissolved in sterile water to prepare a 10 mM stock solution and diluted with sterile saline for administration. The compound was administered by intraperitoneal injection at doses of 12 or 24 mg/kg (200 μL per mouse) on embryonic days E12.5, E13.0, and E13.5. Control animals received an equivalent volume of vehicle. The lower dose, which was associated with a low incidence of cleft palate in wild-type embryos, was used to examine genetic sensitization in *Chst11*-*KO* embryos. Embryos were collected at E16.5, and the incidence of cleft palate was assessed by gross examination of palatal shelf fusion. Embryonic survival was also recorded.

### Pharmacological treatment of primary palatal mesenchymal cells

Primary PM cells were treated with recombinant mouse BMP4 (Cat. No. 315-27, PeproTech), LDN-193189 (Cat. No. S7507, Selleck Chemicals), rapamycin (Cat. No. S1039, Selleck Chemicals), or MA-5 (Cat. No. SML3166, Sigma-Aldrich) at concentrations and for durations appropriate to each assay. For ATP measurements, cells were treated with MA-5 (3 or 10 μM) for 4 h, or with BMP4 (10 or 50 ng/mL), LDN-193189 (50, 200, or 500 nM), or rapamycin (20 or 100 nM) for 24 h. For analysis of BMP signaling responsiveness, control and *Chst11*-deficient PM cells were stimulated with BMP4 (10 or 100 ng/mL) for 30 min before protein extraction. For OCR measurements, cells were treated with LDN-193189 (100 nM) or rapamycin (20 nM) for 12 h, as described above.

### Quantitative real-time PCR

Total RNA was extracted from primary PM cells using RNeasy Mini Kit (Qiagen, Germany) and reverse-transcribed into cDNA using oligo(dT) primers and reverse transcriptase (Takara Bio, Japan), as previously described (Inubushi et al., 2012). For real-time PCR, cDNA were amplified with TaqMan Fast Universal PCR Master Mix (Applied Biosystems, Foster City, CA). Data acquisition and analysis were performed with a Step One Real-Time PCR System using Step One Software, Version 2.1 (Applied Biosystems). The relative quantities of the target and reference genes were determined from their respective standard curves, and target gene expression levels were normalized to those of *Actb*. The PCR products were quantified using as the reference gene β-actin (Actb). The TaqMan probes and primer sets for detection of *Chst11* (Mm00517562_m1) and *Actb* (Mm02619580_g1) were purchased from Applied Biosystems.

### Immunoblotting

Palatal shelf tissues or cultured PM cells were lysed in RIPA buffer containing Triton-X 100, protease (Cat No; 03969-21, Nacalai) and phosphatase inhibitor cocktails (Cat No. 07575-51, Nacalai). Protein concentrations were determined using the Bradford assay. Equal amounts of protein (10 μg) was subjected to SDS-PAGE on 8%–16% Tris-glycine gels (Thermo Fisher Scientific), followed by electroblotting onto an Immobilon PVDF membrane (Immobilon-P, Millipore). The ECL Western Blotting Substrate (Thermo Fisher Scientific) was used to detect signals. Membranes were blocked with 5% non-fat dry milk in Tris-buffered saline containing 0.1% Tween-20 (TBST) and incubated with primary antibodies overnight at 4 °C. The following primary antibodies were used: anti-phospho-p70S6K (Cat No. 9234, Cell Signaling Technology, 1:1000), anti-p70S6K (Cat No. 9202; Cell Signaling Technology, 1:1000), anti-phospho-Smad1/5/9 (Cat No. 13820, Cell Signaling Technology, 1:1000), anti-Smad1/5/9 (Cat No. STJ95690, St John’s Laboratory; 1:1000), anti-Total OXPHOS Rodent antibody cocktail (Cat No. ab110413, abcam; 1:250), and anti-α-Tublin (Cat No. 2144, Cell Signaling Technology, 1:1000) as a loading control. After washing, membranes were incubated with Goat anti-mouse IgG (H + L)-horseradish peroxidase–conjugated secondary antibody (Cat No. 1706516, Bio-Rad) or Goat anti-rabbit IgG (H + L)-horseradish peroxidase–conjugated secondary antibody (Cat No. 1706515, Bio-Rad) for 1 h at room temperature. Signals were detected using enhanced chemiluminescence (ECL) reagents (Chemi-Lumi One, Nacalai, Japan) and visualized with a chemiluminescence imaging system (iBright FL 1500 imaging system, Thermo Fisher Scientific).

### Immunofluorescence staining

Immunostaining of frozen sections was performed as previously described (Inubushi, Nozawa, Matsumoto, Irie, & Yamaguchi, 2017). Cryosections were air-dried and rehydrated in PBS. Sections were blocked with 5% BSA and 0.3% Triton-X100 in PBS for 60 minutes at room temperature. Primary antibodies were diluted in blocking solution and incubated overnight at 4 °C. The following primary antibodies were used: anti-phospho-Smad1/5/9 (Cat No. 13820, Cell Signaling Technology, 1:200), anti–phospho-S6 (Cat No. 5364, Cell Signaling Technology, 1:200), and anti-Ki67 (clone SP6, Cat. No. ab16667, Abcam, 1:200). After washing in PBS, sections were incubated with donkey anti-rabbit IgG Alexa Fluor 555 conjugate (Invitrogen, A-31572, 1:500) and DAPI (Dojindo, D523, 1:250) for 1 hours at room temperature. Sections were mounted using aqueous fluorescence mounting medium (DAKO). Images were acquired using all-in-one fluorescence microscope (Keyence BZ-X710) with identical acquisition settings for all experimental groups.

For quantitative analysis of mesenchymal proliferation following MA-5 treatment, Ki67-positive cells were counted in anatomically matched regions of the palatal mesenchyme. The density of proliferating cells was calculated by normalizing the number of Ki67-positive cells to the corresponding mesenchymal tissue area. Three biologically independent embryos per group were analyzed.

### JASPAR-based SMAD5 motif analysis

The 20-kb region upstream of the canonical mouse *Chst11* transcription start site was retrieved from Ensembl using the GRCm39 reference assembly. The SMAD5 position-frequency matrix was obtained from the JASPAR CORE vertebrate collection and converted to a log-odds position-weight matrix assuming uniform nucleotide background frequencies. The PWM was normalized to its theoretical score range (0–1), and both DNA strands were scanned using Biostrings. Motif matches with normalized PWM scores ≥0.60 were retained. For regional visualization, the upstream interval was divided into 250-bp bins and the maximum motif score within each bin was calculated. Motif abundance was evaluated across score thresholds of 0.60–0.90, and the 10 highest-scoring sites were ranked according to normalized PWM score. PWM scores were interpreted as sequence-level motif similarity rather than direct evidence of SMAD5 occupancy.

### Statistical analysis

Biologically independent replicates were defined as samples derived from different animals for *in vivo* experiments and independent primary palatal mesenchymal cell preparations derived from different embryos for in vitro experiments, unless otherwise stated. No statistical methods were used to predetermine sample size. Statistical analyses were performed using GraphPad Prism 8 (GraphPad Software, USA), unless otherwise specified. Comparisons between two groups were performed using a two-tailed unpaired Welch’s *t*-test. Comparisons among multiple groups were performed using one-way or two-way ANOVA followed by Tukey’s or Šídák’s multiple-comparison test, as appropriate. The statistical tests used for individual experiments are specified in the corresponding figure legends. For experiments involving both genotype and pharmacological treatment, genotype and treatment were included as factors in the two-way ANOVA. Statistical analyses of oxygen consumption rate (OCR) profiles and CAGE-derived gene-expression data are described in the corresponding Methods sections. To account for potential correlations among embryos from the same litter in the MA-5 intervention experiment (Fig. 4A), cleft palate incidence in *Chst11*-*KO* embryos was analyzed using a binomial generalized linear mixed-effects model (GLMM), with treatment as a fixed effect and litter as a random intercept. The statistical significance of the treatment effect was assessed using a likelihood ratio test comparing models with and without the treatment effect. Two-sided Fisher’s exact tests were additionally performed at both the embryo and litter levels as sensitivity analyses. A *P* value < 0.05 was considered statistically significant. Data are presented as mean ± SD, unless otherwise stated. Exact sample sizes (*n*), definitions of biological replicates, and statistical tests used for individual experiments are provided in the corresponding figure legends. Immunostaining experiments were repeated independently at least three times with similar results. No randomization was used to allocate experimental groups, and no animals were excluded from the analyses. Investigators were blinded to genotype during image quantification. No additional covariates were included in the statistical models.

## References

Bhattacharya, D., Azambuja, A. P., & Simoes-Costa, M. (2020). Metabolic Reprogramming Promotes Neural Crest Migration via Yap/Tead Signaling. Dev Cell, 53(2), 199–211.e196. doi:10.1016/j.devcel.2020.03.005

Bhattacharya, D., Khan, B., & Simoes-Costa, M. (2021). Neural crest metabolism: At the crossroads of development and disease. Dev Biol, 475, 245–255. doi:10.1016/j.ydbio.2021.01.018

Conley, Z. R., Hague, M., Kurosaka, H., Dixon, J., Dixon, M. J., & Trainor, P. A. (2016). A quantitative method for defining high-arched palate using the Tcof1(+/-) mutant mouse as a model. Dev Biol, 415(2), 296–305. doi:10.1016/j.ydbio.2015.12.020

Couchman, J. R., & Pataki, C. A. (2012). An introduction to proteoglycans and their localization. J Histochem Cytochem, 60(12), 885–897. doi:10.1369/0022155412464638

Cunningham, J. T., Rodgers, J. T., Arlow, D. H., Vazquez, F., Mootha, V. K., & Puigserver, P. (2007). mTOR controls mitochondrial oxidative function through a YY1-PGC-1alpha transcriptional complex. Nature, 450(7170), 736–740. doi:10.1038/nature06322

Dassule, H. R., Lewis, P., Bei, M., Maas, R., & McMahon, A. P. (2000). Sonic hedgehog regulates growth and morphogenesis of the tooth. Development, 127(22), 4775–4785. doi:10.1242/dev.127.22.4775

Dixon, M. J., Marazita, M. L., Beaty, T. H., & Murray, J. C. (2011). Cleft lip and palate: understanding genetic and environmental influences. Nat Rev Genet, 12(3), 167–178. doi:10.1038/nrg2933

Enomoto, H., Nelson, C. M., Somerville, R. P., Mielke, K., Dixon, L. J., Powell, K., & Apte, S. S. (2010). Cooperation of two ADAMTS metalloproteases in closure of the mouse palate identifies a requirement for versican proteolysis in regulating palatal mesenchyme proliferation. Development, 137(23), 4029–4038. doi:10.1242/dev.050591

Folmes, C. D., Dzeja, P. P., Nelson, T. J., & Terzic, A. (2012). Metabolic plasticity in stem cell homeostasis and differentiation. Cell Stem Cell, 11(5), 596–606. doi:10.1016/j.stem.2012.10.002

Folmes, C. D., & Terzic, A. (2014). Metabolic determinants of embryonic development and stem cell fate. Reprod Fertil Dev, 27(1), 82–88. doi:10.1071/RD14383

Frantz, C., Stewart, K. M., & Weaver, V. M. (2010). The extracellular matrix at a glance. J Cell Sci, 123(Pt 24), 4195–4200. doi:10.1242/jcs.023820

Gato, A., Martinez, M. L., Tudela, C., Alonso, I., Moro, J. A., Formoso, M. A., . . . Martínez-Alvarez, C. (2002). TGF-beta(3)-induced chondroitin sulphate proteoglycan mediates palatal shelf adhesion. Dev Biol, 250(2), 393–405.

Hintze, V., Samsonov, S. A., Anselmi, M., Moeller, S., Becher, J., Schnabelrauch, M., . . . Pisabarro, M. T. (2014). Sulfated glycosaminoglycans exploit the conformational plasticity of bone morphogenetic protein-2 (BMP-2) and alter the interaction profile with its receptor. Biomacromolecules, 15(8), 3083–3092. doi:10.1021/bm5006855

Ibrahim, I., Serrano, M. J., Ruest, L. B., & Svoboda, K. K. H. (2017). Biglycan and Decorin Expression and Distribution in Palatal Adhesion. J Dent Res, 96(12), 1445–1450. doi:10.1177/0022034517722783

Ida-Yonemochi, H., Morita, W., Sugiura, N., Kawakami, R., Morioka, Y., Takeuchi, Y., . . . Takeuchi, K. (2018). Craniofacial abnormality with skeletal dysplasia in mice lacking chondroitin sulfate N-acetylgalactosaminyltransferase-1. Sci Rep, 8(1), 17134. doi:10.1038/s41598-018-35412-5

Inubushi, T., Kawazoe, A., Miyauchi, M., Kudo, Y., Ao, M., Ishikado, A., . . . Takata, T. (2012). Molecular mechanisms of the inhibitory effects of bovine lactoferrin on lipopolysaccharide-mediated osteoclastogenesis. J Biol Chem, 287(28), 23527–23536. doi:10.1074/jbc.M111.324673

Inubushi, T., Nakanishi, Y., Abe, M., Takahata, Y., Nishimura, R., Kurosaka, H., . . . Yamaguchi, Y. (2022). The cell surface hyaluronidase TMEM2 plays an essential role in mouse neural crest cell development and survival. PLoS Genet, 18(7), e1009765. doi:10.1371/journal.pgen.1009765

Inubushi, T., Nozawa, S., Matsumoto, K., Irie, F., & Yamaguchi, Y. (2017). Aberrant perichondrial BMP signaling mediates multiple osteochondromagenesis in mice. JCI Insight, 2(15), e90049. doi:10.1172/jci.insight.90049

Iozzo, R. V., & Schaefer, L. (2015). Proteoglycan form and function: A comprehensive nomenclature of proteoglycans. Matrix Biol, 42, 11–55. doi:10.1016/j.matbio.2015.02.003

Karner, C. M., Lee, S. Y., & Long, F. (2017). Bmp Induces Osteoblast Differentiation through both Smad4 and mTORC1 Signaling. Mol Cell Biol, 37(4). doi:10.1128/MCB.00253-16

Klüppel, M., Vallis, K. A., & Wrana, J. L. (2002). A high-throughput induction gene trap approach defines C4ST as a target of BMP signaling. Mech Dev, 118(1-2), 77–89. doi:10.1016/s0925-4773(02)00198-3

Klüppel, M., Wight, T. N., Chan, C., Hinek, A., & Wrana, J. L. (2005). Maintenance of chondroitin sulfation balance by chondroitin-4-sulfotransferase 1 is required for chondrocyte development and growth factor signaling during cartilage morphogenesis. Development, 132(17), 3989–4003. doi:10.1242/dev.01948

Kouskoura, T., Kozlova, A., Alexiou, M., Blumer, S., Zouvelou, V., Katsaros, C., . . . Graf, D. (2013). The etiology of cleft palate formation in BMP7-deficient mice. PLoS One, 8(3), e59463. doi:10.1371/journal.pone.0059463

Lan, Y., Xu, J., & Jiang, R. (2015). Cellular and Molecular Mechanisms of Palatogenesis. Curr Top Dev Biol, 115, 59–84. doi:10.1016/bs.ctdb.2015.07.002

Li, Y., Laue, K., Temtamy, S., Aglan, M., Kotan, L. D., Yigit, G., . . . Wollnik, B. (2010). Temtamy preaxial brachydactyly syndrome is caused by loss-of-function mutations in chondroitin synthase 1, a potential target of BMP signaling. Am J Hum Genet, 87(6), 757–767. doi:10.1016/j.ajhg.2010.10.003

Lohmander, S. (1988). Proteoglycans of joint cartilage. Structure, function, turnover and role as markers of joint disease. Baillieres Clin Rheumatol, 2(1), 37–62. doi:10.1016/s0950-3579(88)80004-9

Martinelli, M., Palmieri, A., Carinci, F., & Scapoli, L. (2020). Non-syndromic Cleft Palate: An Overview on Human Genetic and Environmental Risk Factors. Front Cell Dev Biol, 8, 592271. doi:10.3389/fcell.2020.592271

Miyazaki, T., Miyauchi, S., Tawada, A., Anada, T., Matsuzaka, S., & Suzuki, O. (2008). Oversulfated chondroitin sulfate-E binds to BMP-4 and enhances osteoblast differentiation. J Cell Physiol, 217(3), 769–777. doi:10.1002/jcp.21557

Murray, J. C. (2002). Gene/environment causes of cleft lip and/or palate. Clin Genet, 61(4), 248–256. doi:10.1034/j.1399-0004.2002.610402.x

Nandini, C. D., & Sugahara, K. (2006). Role of the sulfation pattern of chondroitin sulfate in its biological activities and in the binding of growth factors. Adv Pharmacol, 53, 253–279. doi:10.1016/S1054-3589(05)53012-6

Paronett, E. M., Bryan, C. A., Maynard, M. E., Goroff, J. A., Meechan, D. W., LaMantia, A. S., & Maynard, T. M. (2023). Ranbp1 modulates morphogenesis of the craniofacial midline in mouse models of 22q11.2 deletion syndrome. Hum Mol Genet, 32(12), 1959–1974. doi:10.1093/hmg/ddad030

Rozario, T., & DeSimone, D. W. (2010). The extracellular matrix in development and morphogenesis: a dynamic view. Dev Biol, 341(1), 126–140. doi:10.1016/j.ydbio.2009.10.026

Shyh-Chang, N., Daley, G. Q., & Cantley, L. C. (2013). Stem cell metabolism in tissue development and aging. Development, 140(12), 2535–2547. doi:10.1242/dev.091777

Skarnes, W. C., Rosen, B., West, A. P., Koutsourakis, M., Bushell, W., Iyer, V., . . . Bradley, A. (2011). A conditional knockout resource for the genome-wide study of mouse gene function. Nature, 474(7351), 337–342. doi:10.1038/nature10163

Soares da Costa, D., Reis, R. L., & Pashkuleva, I. (2017). Sulfation of Glycosaminoglycans and Its Implications in Human Health and Disorders. Annu Rev Biomed Eng, 19, 1–26. doi:10.1146/annurev-bioeng-071516-044610

Tian, J., Ling, L., Shboul, M., Lee, H., O’Connor, B., Merriman, B., . . . Reversade, B. (2010). Loss of CHSY1, a secreted FRINGE enzyme, causes syndromic brachydactyly in humans via increased NOTCH signaling. Am J Hum Genet, 87(6), 768–778. doi:10.1016/j.ajhg.2010.11.005

Tippetts, T. S., Sieber, M. H., & Solmonson, A. (2023). Beyond energy and growth: the role of metabolism in developmental signaling, cell behavior and diapause. Development, 150(20). doi:10.1242/dev.201610

Urra, F. A., Fuentes-Retamal, S., Palominos, C., Rodríguez-Lucart, Y. A., López-Torres, C., & Araya-Maturana, R. (2021). Extracellular Matrix Signals as Drivers of Mitochondrial Bioenergetics and Metabolic Plasticity of Cancer Cells During Metastasis. Front Cell Dev Biol, 9, 751301. doi:10.3389/fcell.2021.751301

Watanabe, H., Kimata, K., Line, S., Strong, D., Gao, L. Y., Kozak, C. A., & Yamada, Y. (1994). Mouse cartilage matrix deficiency (cmd) caused by a 7 bp deletion in the aggrecan gene. Nat Genet, 7(2), 154–157. doi:10.1038/ng0694-154

Yamauchi, S., Mita, S., Matsubara, T., Fukuta, M., Habuchi, H., Kimata, K., & Habuchi, O. (2000). Molecular cloning and expression of chondroitin 4-sulfotransferase. J Biol Chem, 275(12), 8975–8981. doi:10.1074/jbc.275.12.8975

Yan, D., & Lin, X. (2009). Shaping morphogen gradients by proteoglycans. Cold Spring Harb Perspect Biol, 1(3), a002493. doi:10.1101/cshperspect.a002493

Yang, J., Zhu, L., Pan, H., Ueharu, H., Toda, M., Yang, Q., . . . Mishina, Y. (2024). A BMP-controlled metabolic/epigenetic signaling cascade directs midfacial morphogenesis. J Clin Invest, 134(8). doi:10.1172/JCI165787

Yoshida, Y., Inubushi, T., Yokoyama, M., Nag, P., Sasaki, J. I., Oka, A., . . . Yamashiro, T. (2024). Slc26a2-mediated sulfate metabolism is important in tooth development. Dis Model Mech, 17(12). doi:10.1242/dmm.052107

Zhang, B., & Chi, L. (2021). Chondroitin Sulfate/Dermatan Sulfate-Protein Interactions and Their Biological Functions in Human Diseases: Implications and Analytical Tools. Front Cell Dev Biol, 9, 693563. doi:10.3389/fcell.2021.693563

Zhang, H., Tsui, C. K., Garcia, G., Joe, L. K., Wu, H., Maruichi, A., . . . Dillin, A. (2024). The extracellular matrix integrates mitochondrial homeostasis. Cell, 187(16), 4289–4304.e4226. doi:10.1016/j.cell.2024.05.057

